# GABRP loss and OXTR/INHBA gain mark a functional-resistance-associated state in progestin-insensitive endometrial lesions

**DOI:** 10.64898/2026.12.08.772187

**Authors:** Baiping Mao, Mingzheng Li, Mengyao Yin, Zihan Zhao, Qianyu Wang, Wenjie Sun, Congying Xie, Linxi Li

**Affiliations:** Department of Anesthesiology and Perioperative Medicine, The Second Affiliated Hospital and Yuying Children’s Hospital of Wenzhou Medical University, Wenzhou 325000, China; Zhejiang Engineering Research Center for Innovation and Application of Intelligent Radiotherapy Technology, The Second Affiliated Hospital and Yuying Children’s Hospital of Wenzhou Medical University, Wenzhou 325000, China; Department of Radiation and Medical Oncology, The First Affiliated Hospital of Wenzhou Medical University, Wenzhou 325000, China

**Keywords:** endometrial cancer, progesterone resistance, GABRP, OXTR, INHBA, tumor microenvironment, fertility-sparing therapy, GABA-A receptor

## Abstract

**Background:** PGR immunohistochemistry guides fertility-sparing progestin therapy in endometrial cancer (EC), but many PGR-positive tumors fail. We tested whether a cell-resolved resistance state, rather than PGR loss alone, is associated with this.

**Methods:** We re-analyzed transcriptomes: GSE201926 (6 progestin-insensitive [PIS] vs 6 sensitive [PS] endometrial lesions) for discovery; TCGA-UCEC, GSE17025 (91 tumors vs 11 normal) and GSE121367 (Ishikawa vs MPA-resistant cells) as supportive sets; and GSE173682 (11 tumors; 77,888 cells) plus GSE251923 for localization.

**Results:** PIS lesions showed GABRP loss (log2FC −3.47; adjusted P = 5.4 × 10⁻⁵), OXTR gain (+2.95; 2.4 × 10⁻⁷) and INHBA gain (+3.13; 4.4 × 10⁻⁷), whereas PGR was not lower (+0.66; adjusted P = 0.58). In TCGA-UCEC, GABRP correlated with PGR/ESR1 and grade, but the tumor–normal difference was not significant (P = 0.16); GSE17025 showed lower GABRP in tumors (−3.24; P < 0.001). OXTR was gained in MPA-resistant cells (+2.08; P < 0.001), while OXTR/INHBA did not reach significance in tumor–normal comparisons. Single-cell analysis localized GABRP to epithelium; INHBA/OXTR compartments were resolved in GSE173682 only. In-sample index separated PIS from PS but lacks external validation.

**Conclusions:** The state is associated with epithelial GABRP loss and OXTR–INHBA gain; PGR mRNA did not differ between PIS and PS lesions. Clinical validation is required.

## Introduction

Endometrial cancer (EC) is the most common gynecologic malignancy in high-income settings, and its incidence is rising in younger women [1,2,3]. For young patients with atypical hyperplasia or early-stage endometrioid EC who wish to preserve fertility, progestin-based therapy is the standard alternative to hysterectomy [4,5,6]. Response is currently predicted mainly by PGR immunohistochemistry, but PGR positivity is neither necessary nor sufficient for response: some PGR-positive tumors fail therapy, whereas occasional PGR-low tumors respond [4,7,8]. This gap indicates that the presence of the receptor does not guarantee an intact downstream progesterone program.

The decision to pursue fertility-sparing therapy is further complicated by the lack of prospectively validated molecular predictors: PGR is usually assessed semiquantitatively, cut-offs vary between centers, and the endometrial biopsy used for diagnosis may not represent the whole tumor. These practical limitations motivate the search for composite, compartment-aware biomarkers that can be measured on the same specimen.

Progesterone resistance has been attributed to PGR loss, PGR isoform imbalance, epigenetic silencing (including ARID1A-dependent regulation of PGR [9]), and activation of bypass signaling [7,10,11,12,13]. These mechanisms are not mutually exclusive, and most have been studied in bulk tissue or cell lines, where the contribution of distinct cell compartments cannot be resolved. In particular, epithelial differentiation programs and stromal remodeling are intertwined in the endometrium; single-cell atlases of normal endometrium have defined epithelial, stromal and immune states [14], and a resistance state may be distributed across cell types rather than confined to tumor cells.

GABRP encodes the π subunit of the γ-aminobutyric acid type A (GABA-A) receptor. In the endometrium, GABRP is regulated by HOXA10 and progesterone and has been linked to decidualization and epithelial differentiation [15]. In cancer, GABRP has been implicated in pancreatic gemcitabine resistance [16], reported as a prognostic marker in lung squamous cell carcinoma [17] and oesophageal cancer [18], and GABA-A receptor π subunits can form channels that stimulate ERK through a G-protein-dependent pathway [19]. Integrated transcriptomic analyses have implicated multiple activated pathways in EC [20]. GABA-A receptors are also the principal targets of propofol and volatile anesthetics [21], making GABRP a potential intersection between endocrine and anesthetic biology. However, GABRP has not been studied in the context of progesterone resistance in EC.

OXTR encodes the oxytocin receptor, whose expression in reproductive tissues is regulated by steroids and is sensitive to the hormonal milieu [22]. INHBA encodes activin A, a TGF-β superfamily ligand with established roles in reproductive biology and stromal remodeling [23]. Both are plausible bypass or microenvironmental mediators, but their relationship to PGR status and clinical progesterone resistance is unknown.

We therefore asked whether a cell-type-resolved state—rather than PGR expression alone—distinguishes progestin-insensitive from sensitive endometrial lesions. Using one discovery cohort and three supportive datasets with different endpoints, combined with single-cell localization, we identify a GABRP-low/OXTR-high/INHBA-high state that is associated with, but does not define, progestin insensitivity. The results support a two-step model in which epithelial GABRP loss and stromal/epithelial OXTR–INHBA gain are associated with “functional” progesterone resistance. Throughout, we use “functional-resistance-associated” operationally to denote a transcriptomic state enriched in PIS lesions, not a measured functional assay.

## Results

### Cohort characteristics

Six public datasets were analyzed (Supplementary Table S1). The discovery cohort (GSE201926) comprised 12 endometrial lesions (4 endometrioid EC and 8 atypical hyperplasia) classified as PIS (n = 6) or PS (n = 6) before progestin treatment [24]. The public matrix contains 12 samples (6/6), whereas the original study reported 7 PIS and 7 PS cases [24]; we used the 12 public samples and did not re-derive the labels. Each group contained 2 EEC and 4 EAH lesions; per-sample annotation is provided in Supplementary Table S1b. Histology composition was balanced across groups (2 EEC and 4 EAH each), and the PIS–PS difference persisted after adjustment for histology and age (β = −2.62, P = 0.0017; Supplementary Table S1c). Supportive cohorts included TCGA-UCEC (176 tumors and 24 adjacent normals), GSE17025 (91 stage I EC and 11 normal/atrophic endometria) and GSE121367 (3 Ishikawa and 3 MPA-resistant IshikawaPR cell lines). Localization used GSE173682 (11 gynecologic tumors; 77,888 cells after QC) and GSE251923 (2 EC; 17,546 cells). Because the cohorts differed in platform, sample size and clinical annotation, we prioritized direction consistency across independent datasets and prespecified the supportive endpoints rather than pooling datasets.

### Discovery identifies GABRP loss and OXTR/INHBA gain with PGR mRNA not decreased

The study design is summarized in Fig. 1a. We first compared transcriptomes of 6 PIS and 6 PS endometrial lesions (GSE201926). DESeq2 identified 829 genes with adjusted P < 0.05, including 750 with |log2FC| > 1 (297 up, 453 down). Among the top genes, GABRP was strongly down-regulated in PIS (log2FC −3.47; adjusted P = 5.4 × 10⁻⁵), whereas OXTR (+2.95; 2.4 × 10⁻⁷) and INHBA (+3.13; 4.4 × 10⁻⁷) were strongly up-regulated (Fig. 1b; Supplementary Table S2). The four key genes showed distinct sample-level patterns across PIS and PS lesions (Fig. 1c,d). In contrast, PGR was not lower in PIS (+0.66; adjusted P = 0.58), and ESR1 was unchanged (−0.26; adjusted P = 0.79) (Fig. 1e). After adjustment for EPCAM in an OLS model, the PIS–PS difference remained (β = −2.59, P = 0.0056; Supplementary Table S2j), indicating that it was not solely a consequence of lower epithelial content (Fig. 1f).

**Figure 1.**
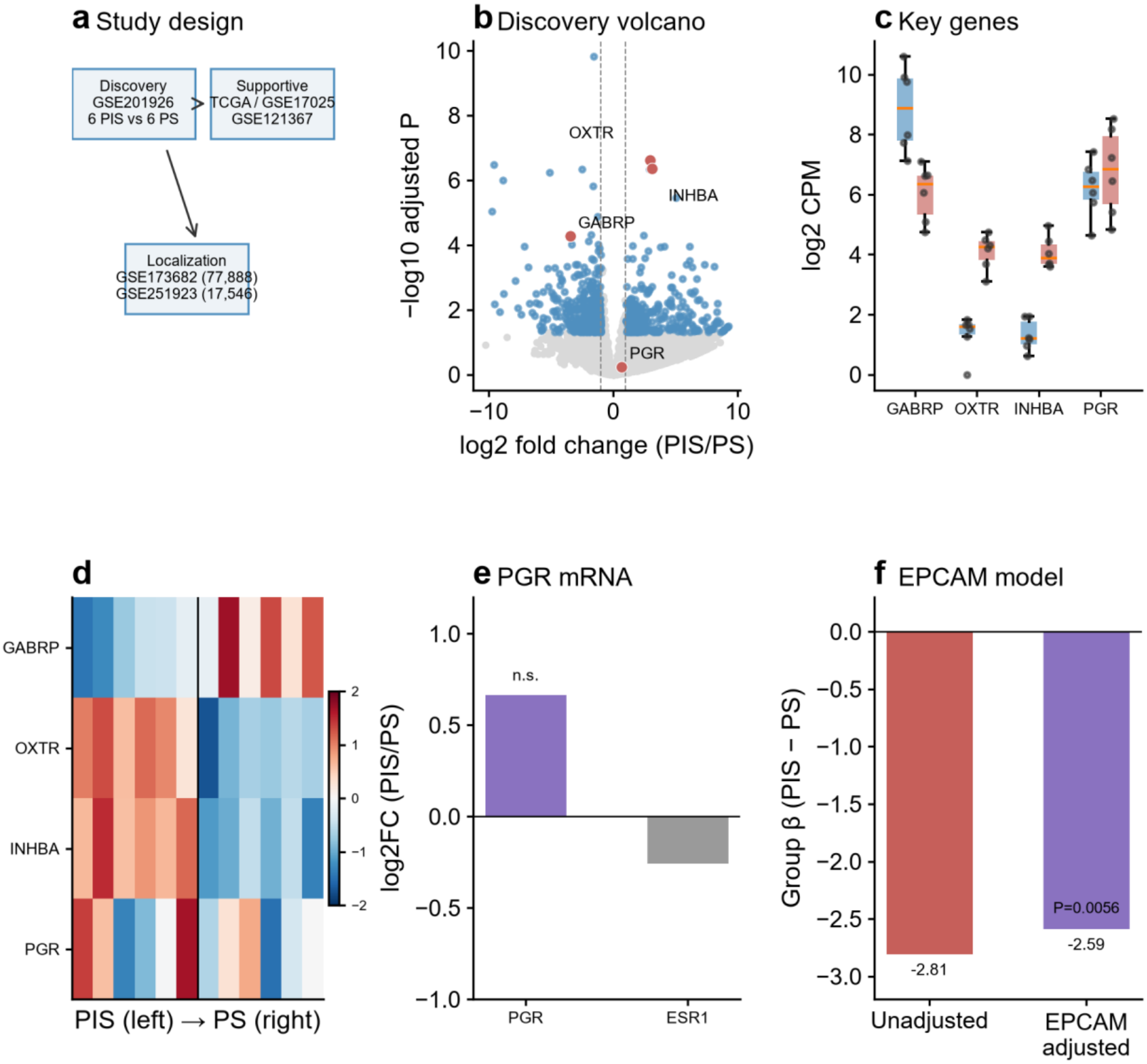
Discovery of a GABRP-low/OXTR-high/INHBA-high state in progestin-insensitive endometrial lesions. **a**, Study design. Discovery in GSE201926 (6 progestin-insensitive [PIS] vs 6 sensitive [PS] endometrial lesions; 4 EEC and 8 EAH), supportive analyses in TCGA-UCEC, GSE17025 and GSE121367, and localization in GSE173682 (11 gynecologic tumors; 77,888 cells after QC). **b**, Volcano plot of DESeq2 results (PIS vs PS). Dashed lines: |log2FC| = 1; horizontal dashed line: adjusted P = 0.05. Key genes are highlighted. **c**, log2 CPM of GABRP, OXTR, INHBA and PGR in PS (blue) and PIS (red) samples; boxplots show median and IQR, dots are individual samples. **d**, Row z-scored log2 CPM heatmap of the four genes across 12 samples (PIS left, PS right). **e**, PGR and ESR1 log2 fold changes (DESeq2, PIS/PS); PGR mRNA is not decreased (adjusted P = 0.58). **f**, Unadjusted and EPCAM-adjusted PIS–PS difference (OLS β shown as PIS−PS; P = 0.0056), showing that GABRP loss is not solely explained by lower epithelial content. P values are two-sided Welch t-tests unless otherwise indicated; n = 6 per group. Source data are provided as Supplementary Table S2.

### GABRP loss is supported across independent cohorts and tracks PGR/ESR1 and grade

In TCGA-UCEC, GABRP was numerically lower in tumors than in adjacent normal endometrium but did not reach significance (7.85 vs 9.05; P = 0.16; Fig. 2a), and was positively correlated with PGR (Spearman ρ = 0.25; P = 6.8 × 10⁻⁴) and ESR1 (ρ = 0.21; P = 0.0044) (Fig. 2d; Supplementary Table S3b). GABRP differed across grade (G1 9.75, G2 7.93, G3 7.69; ANOVA P = 0.031); the G1–G3 pairwise comparison was nominal (P = 0.025) but did not survive BH correction (q = 0.075), whereas an EPCAM-adjusted model supported a grade effect (G3 vs G1 β = −2.22, P = 0.003; Supplementary Table S3h), and GABRP–PGR/ESR1 partial correlations controlling EPCAM remained positive (ρ = 0.26/0.24; P < 0.002; Supplementary Table S3i) (Fig. 2e; Supplementary Table S3c). In the external GSE17025 cohort (91 tumors vs 11 normal/atrophic endometria), GABRP was markedly lower in tumors (log2FC −3.24; P < 0.001), together with PGR (−2.24) and ESR1 (−1.27) (Fig. 2b; Supplementary Table S3f). The difference persisted after adjustment for EPCAM or an epithelial score and for ESR1/PGR (β = −2.31, P = 0.0057; Supplementary Table S3j), and GABRP was not strongly correlated with EPCAM/KRT8/KRT18 (|ρ| ≤ 0.15; Supplementary Table S3k). The unadjusted probe-level log2 difference was −3.24, whereas the unadjusted OLS estimate was −3.16, reflecting probe selection and model parameterization. In the MPA-resistant IshikawaPR cell model (GSE121367), GABRP showed a modest decrease (−0.25; P = 0.096) (Fig. 2c; Supplementary Table S3e). Thus, GABRP loss is a reproducible feature of EC and is quantitatively linked to the hormone-receptor program, but the cell-line effect is smaller than the clinical effect (summarized in Fig. 2f).

**Figure 2.**
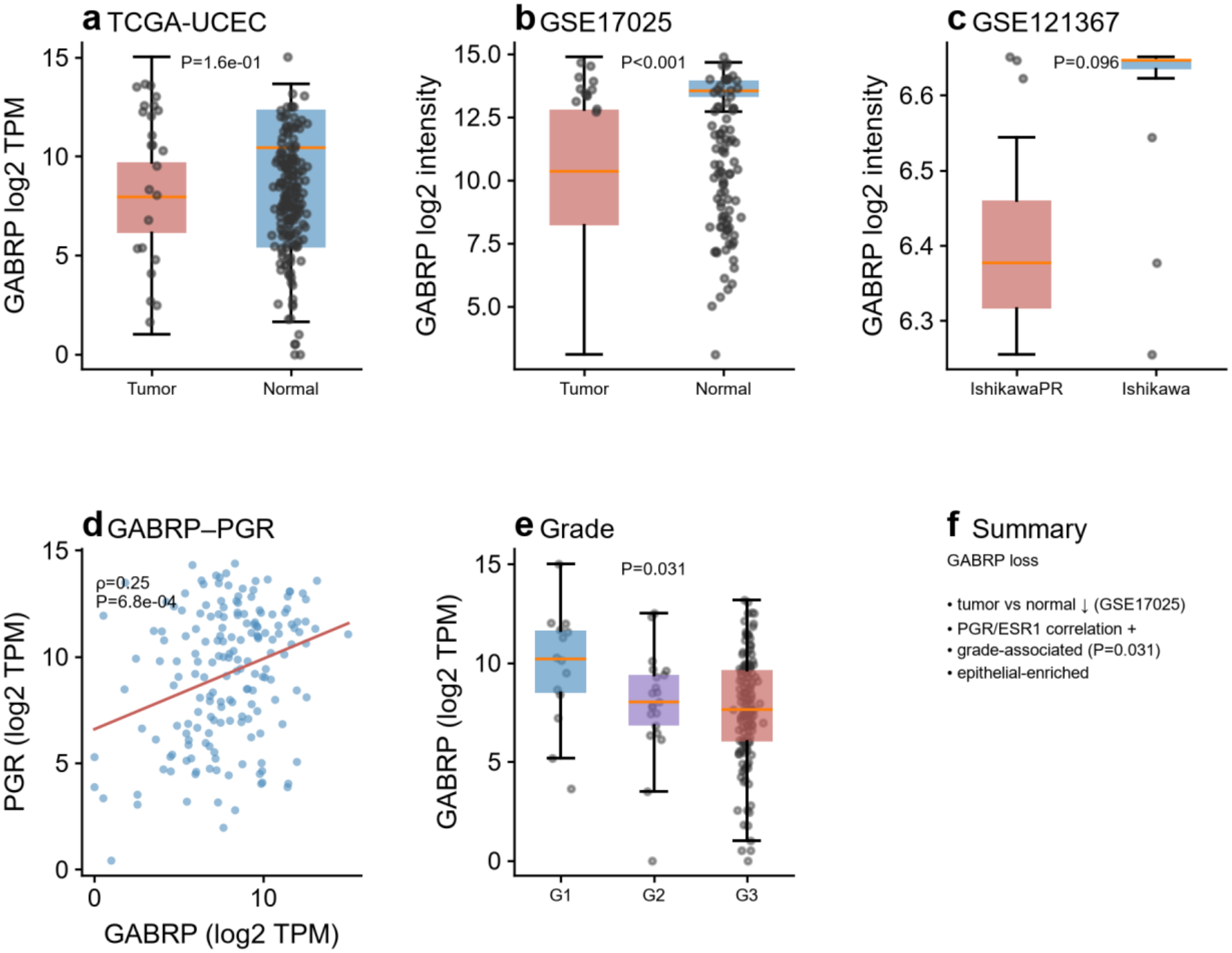
GABRP loss is supported across independent endometrial lesion cohorts. **a**, GABRP expression in TCGA-UCEC tumors (n = 176) and adjacent normal endometrium (n = 24); two-sided Welch t-test (P = 0.16, not significant). **b**, GABRP expression in GSE17025 tumors (n = 91) and normal/atrophic endometrium (n = 11). **c**, GABRP in Ishikawa (n = 3) and MPA-resistant IshikawaPR (n = 3) cells (GSE121367). **d**, GABRP–PGR correlation in TCGA-UCEC tumors (Spearman ρ = 0.25, P = 6.8 × 10⁻⁴; linear fit shown for display only). **e**, GABRP by histological grade in TCGA-UCEC (G1 n = 14, G2 n = 21, G3 n = 137; one-way ANOVA P = 0.031; G1–G3 pairwise P = 0.025, BH q = 0.075; EPCAM-adjusted model P = 0.003). **f**, Summary of GABRP loss (epithelial-enriched; tumor–normal lower in GSE17025; grade-associated). Boxplots show median and IQR; dots are individual samples. Source data are provided as Supplementary Table S3.

### OXTR and INHBA are gained in resistant lesions while PGR mRNA is not decreased

OXTR and INHBA were strongly higher in PIS lesions (Fig. 3a), and both were higher in IshikawaPR cells (OXTR +2.08, P < 0.001; INHBA +0.41, P = 0.0036) (Fig. 3b; Supplementary Table S3e). In TCGA-UCEC, neither OXTR nor INHBA was correlated with PGR or ESR1 (|ρ| ≤ 0.06), indicating that their gain is not simply a readout of hormone-receptor status (Fig. 3c; Supplementary Table S3b). Critically, in GSE17025, neither OXTR (−0.24; P = 0.50) nor INHBA (+1.08; P = 0.15) reached significance in tumor–normal comparisons (Fig. 3d; Supplementary Table S3f). Similar small, non-significant differences were observed in TCGA-UCEC (OXTR −0.06, P = 0.87; INHBA −0.83, P = 0.084), although the normal sample size limits equivalence testing. Thus, OXTR/INHBA gain is resistance-associated and was not explained by a tumor–normal difference; however, these comparisons were underpowered, so we do not claim specificity. GABRP loss, by contrast, is shared by both processes.

**Figure 3.**
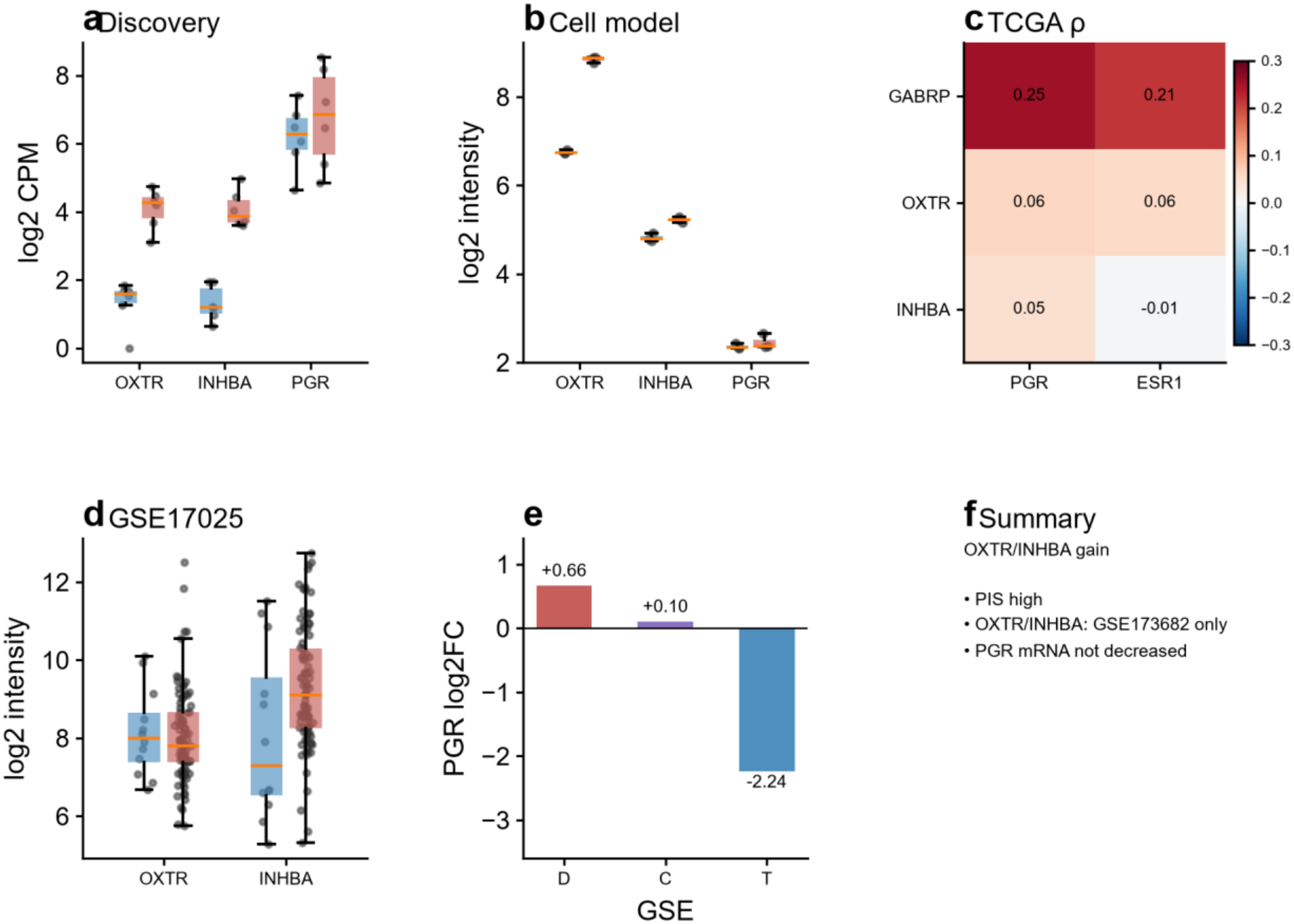
OXTR and INHBA are gained in progestin-insensitive lesions while PGR mRNA is not decreased. **a**, OXTR, INHBA and PGR log2 CPM in PS (blue) and PIS (red) samples from GSE201926 (n = 6 per group). **b**, OXTR, INHBA and PGR in Ishikawa (blue) and IshikawaPR (red) cells (n = 3 per group; GSE121367). **c**, Spearman correlations of GABRP, OXTR and INHBA with PGR and ESR1 in TCGA-UCEC tumors (n = 176). **d**, OXTR and INHBA in GSE17025 tumors (n = 91) vs normal endometrium (n = 11); neither reached significance (P = 0.50 and P = 0.15, respectively). This is consistent with, but does not prove, a resistance association rather than tumor initiation. **e**, PGR log2 fold change across the discovery, cell-line and external cohorts; the discovery bar is DESeq2, whereas the cell-line and tissue bars are microarray log2 fold changes. D, discovery (GSE201926); C, cell model (GSE121367); T, tissue (GSE17025). PGR mRNA is not decreased in PIS or MPA-resistant cells. **f**, Summary of the OXTR/INHBA gain. Boxplots show median and IQR; dots are individual samples. Source data are provided as Supplementary Table S3.

PGR was not decreased in PIS lesions (+0.66; adjusted P = 0.58) or in IshikawaPR cells (+0.10; P = 0.44), while it was lower in the tumor-vs-normal comparison of GSE17025 (−2.24; P < 0.001) (Fig. 3e,f); PGR protein was not assessed. This dissociation—PGR mRNA not decreased in the resistant state but lower during tumorigenesis—supports the distinction between “PGR-negative” and “PGR-positive but functionally resistant” endometrial lesions.

### Single-cell analysis reveals an epithelial–stromal compartment switch

To resolve which cells express the three genes, we analyzed GSE173682 (11 gynecologic tumors; 86,729 cells before and 77,888 after QC). After Harmony integration and Leiden clustering, nine major cell types were annotated (Fig. 4a; Supplementary Table S4a). GABRP was highest in epithelial cells (mean log-normalized expression 0.041; 6.3% detectable), with low expression in other compartments (≤0.002) (Fig. 4b,c; Supplementary Table S4b). OXTR was highest in epithelial (0.048; 9.0%) and proliferating cells (0.057; 15.4%). INHBA was predominantly stromal: fibroblasts 1.165 (51.5%) and smooth muscle cells/pericytes 0.750 (39.9%), versus 0.114 (12.2%) in epithelial cells. Donor-level paired analyses confirmed these compartment differences (GABRP epithelial > non-epithelial, P = 0.002; OXTR P = 0.032; INHBA epithelial < non-epithelial, P = 0.001; n = 11 donors) (Fig. 4c; Supplementary Table S4d; per-donor values in Supplementary Fig. S2). BH-adjusted q values across these three tests were 0.003, 0.032 and 0.003, respectively. Merging proliferating cells into the epithelial compartment gave similar results (OXTR P = 0.024; Supplementary Table S4k). Per-sample QC and detection rates for GSE173682 and GSE251923 are provided in Supplementary Tables S4e and S4f. In an endometrial-only sensitivity analysis (5 tumors), the compartment directions were preserved (GABRP epithelial > non-epithelial; INHBA epithelial < non-epithelial), but the donor-level tests were not significant (GABRP and INHBA P = 0.063; OXTR P = 0.125; Supplementary Tables S4g–S4i), reflecting the small donor number.

**Figure 4.**
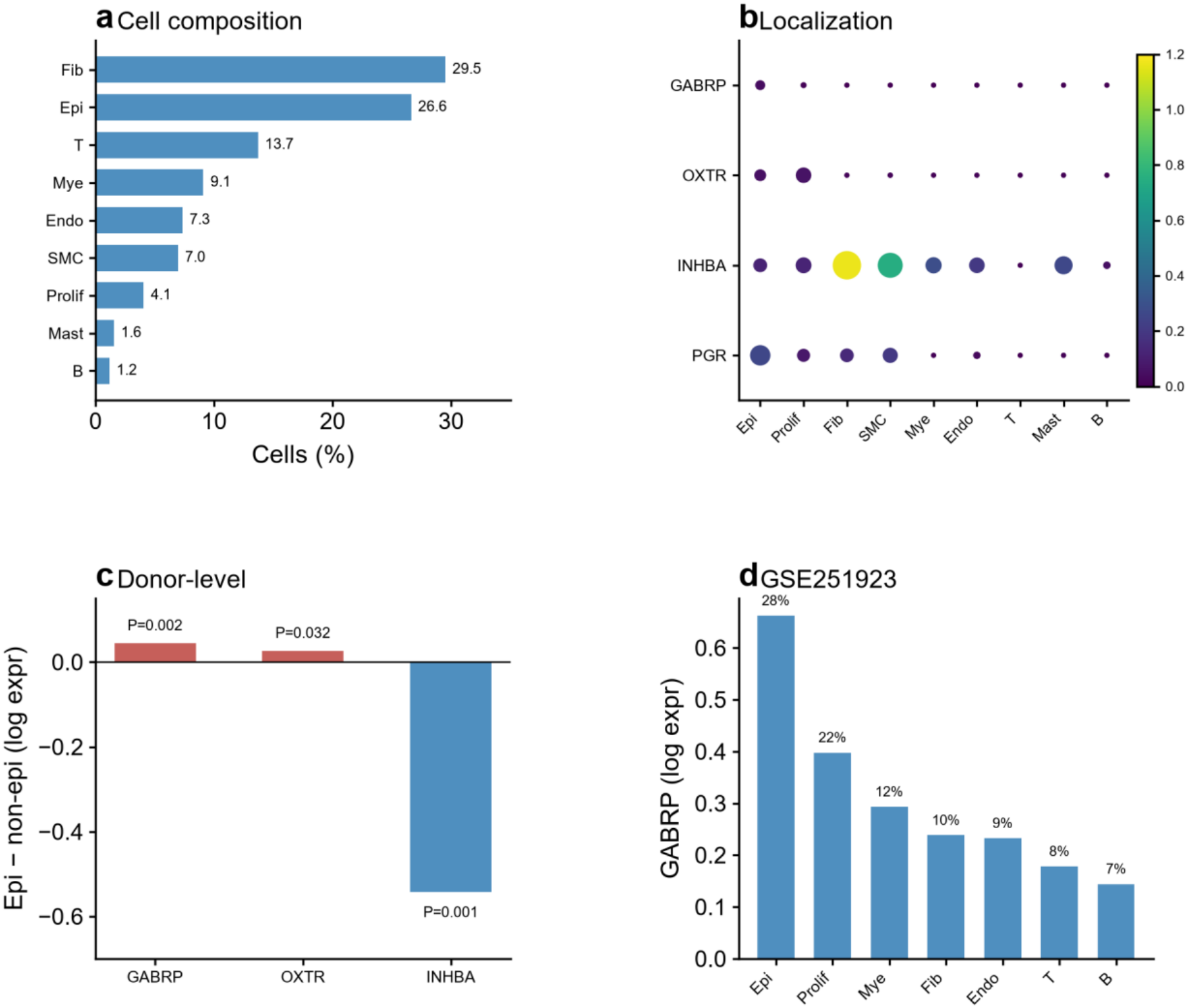
GABRP is epithelial; INHBA and OXTR compartments are resolved in GSE173682. **a**, Cell-type composition of GSE173682 after QC (77,888 cells; 11 tumors). **b**, Dot plot of GABRP, OXTR, INHBA and PGR across nine cell types in GSE173682. Dot size, percentage of cells expressing the gene; color, mean log-normalized expression. **c**, Donor-level difference between epithelial and non-epithelial cells for GABRP, OXTR and INHBA (n = 11 donors; two-sided Wilcoxon signed-rank test). **d**, GABRP expression across cell types in GSE251923 (2 endometrial cancers; 17,546 cells); percentages indicate the fraction of cells with detectable GABRP. Epi, epithelial; Prolif, proliferating; Fib, fibroblast; SMC, smooth muscle cell/pericyte; Mye, myeloid; Endo, endothelial; T, T/NK; Mast, mast cell; B, B/plasma cell. Source data are provided as Supplementary Tables S4a–S4j.

In the independent GSE251923 dataset (2 EC; 17,546 cells), GABRP was also highest in epithelial cells (28.3% detectable), although detectable in other compartments at lower levels (Fig. 4d; Supplementary Table S4j). In the same dataset, OXTR and INHBA were barely detectable (OXTR ≤0.9%, INHBA ≤1.6% across cell types), so GSE251923 supports GABRP localization only, not the OXTR/INHBA compartments. The absolute GABRP detection rate differed between datasets (6.3% vs 28.3%); this may reflect platform, dissociation and sequencing-depth differences, but these were not directly tested. Together, these data support an epithelial GABRP signal; the stromal INHBA and epithelial OXTR assignments were resolved in GSE173682 only and were not testable in GSE251923 (Fig. 4b–d; model in Fig. 6d).

### A composite index separates PIS from PS in discovery, but is exploratory

We next asked whether the three genes could be combined into a simple index. The index (z-scored GABRP minus z-scored OXTR minus z-scored INHBA) separated PIS from PS lesions (PIS −2.54 vs PS +2.54; Cohen’s d = −5.37; P < 0.001) (Fig. 5a; Supplementary Table S5). Because the three genes were selected from the same 12 discovery samples, this separation is an in-sample descriptive result, not an independent performance estimate. Leave-one-out cross-validation was performed only as a supplementary sensitivity analysis (Supplementary Fig. S1); with 12 samples and feature selection performed on the full discovery set, the estimate remains over-optimistic. The index was not correlated with PGR (ρ = −0.22; P = 0.48) (Fig. 5b), indicating that it captures information beyond PGR. The index uses fixed equal weights and no additional tuning on the supportive cohorts; however, the three genes were selected from the discovery DEGs, so the analysis is not independent. The small discovery set remains the dominant limitation; we therefore did not optimize cut-offs or report sensitivity/specificity at a fixed threshold. In TCGA-UCEC, 13/176 tumors (7.4%) were GABRP-low/PGR-high, an expression-defined exploratory subgroup (Fig. 5c; Supplementary Table S3d). These findings are hypothesis-generating and do not support clinical use without external validation (Fig. 5d,e).

**Figure 5.**
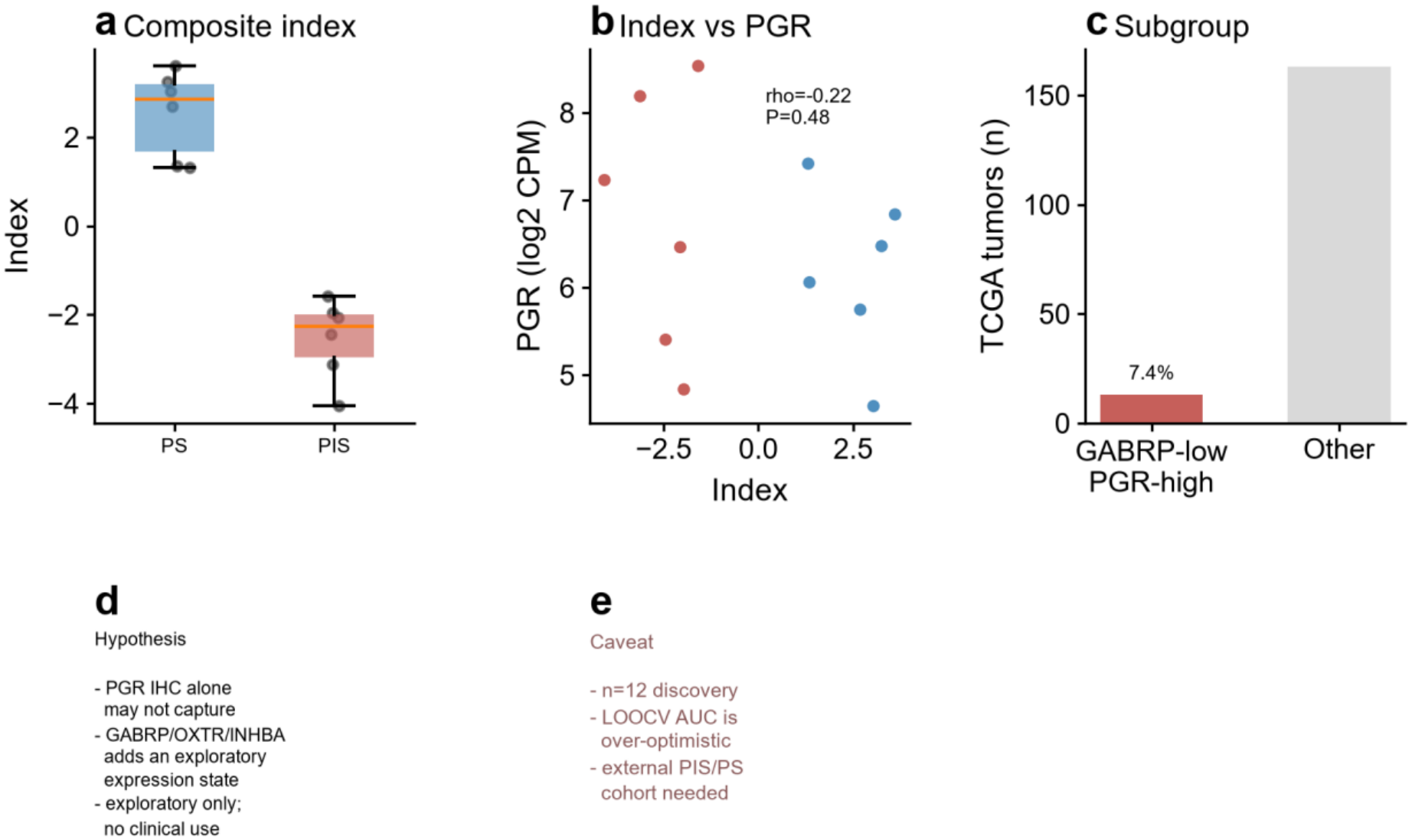
A GABRP–OXTR–INHBA index separates PIS from PS in discovery, but is exploratory. **a**, Composite index (z-scored GABRP minus z-scored OXTR minus z-scored INHBA) in PS (blue) and PIS (red) samples (n = 6 per group). **b**, Index versus PGR expression in GSE201926 (Spearman ρ = −0.22, P = 0.48), showing that the index is not a proxy for PGR. **c**, In TCGA-UCEC, 13/176 tumors (7.4%) are GABRP-low/PGR-high, an expression-defined exploratory subgroup. **d**, Hypothesis: PGR immunohistochemistry alone may not capture the full resistance state, but the GABRP/OXTR/INHBA-based index is exploratory only and has no clinical use at this stage. **e**, Caveats: the discovery cohort is small (n = 12), the index was derived and evaluated in the same 12 samples, and the leave-one-out AUC (Supplementary Fig. S1) is over-optimistic, and an external PIS/PS cohort is required. Source data are provided as Supplementary Table S5.

## Discussion

We identify a cell-type-resolved state that distinguishes progestin-insensitive from sensitive endometrial lesions: epithelial GABRP loss, stromal INHBA gain, and epithelial/proliferative OXTR gain, with PGR mRNA not differing between PIS and PS lesions (Fig. 6a–d). The model reframes progesterone resistance from a binary “PGR-positive vs negative” question to a compartment-level program in which the receptor can be present while the downstream epithelial differentiation program is lost and bypass signals are acquired.

**Figure 6.**
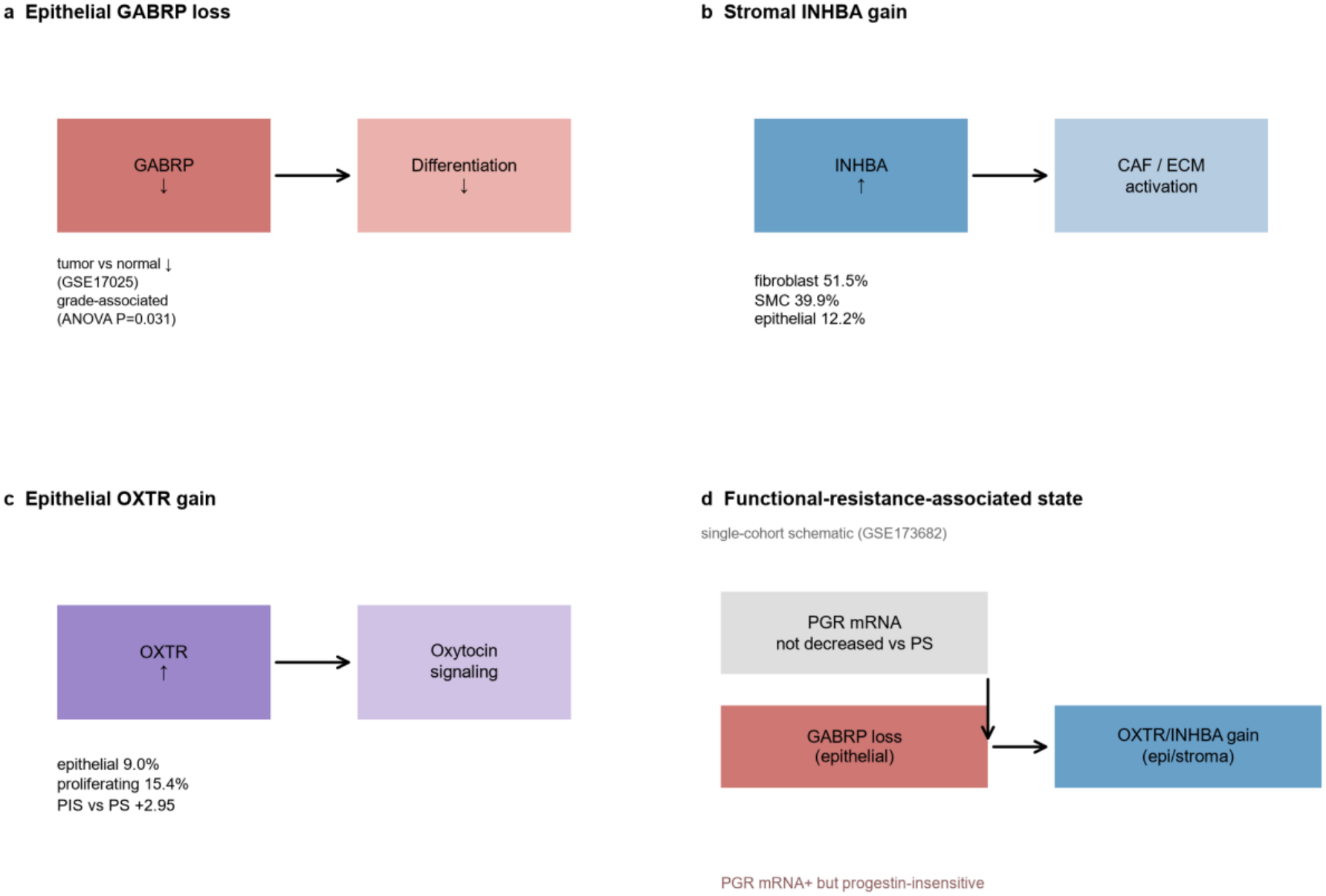
A two-step epithelial–stromal model of a functional-resistance-associated state. **a**, In epithelial cells, GABRP is lower in tumors and associated with grade (tumor vs normal ↓ in GSE17025; ANOVA P = 0.031; positive correlation with PGR/ESR1). **b**, In the stroma, INHBA (activin A) is gained, predominantly in fibroblasts (51.5%) and smooth muscle cells/pericytes (39.9%), consistent with CAF/ECM activation. **c**, In epithelial/proliferating cells, OXTR is gained, consistent with a potential oxytocin-driven bypass. **d**, Integrated model: PGR mRNA did not differ between PIS and PS lesions, while epithelial GABRP loss plus stromal INHBA gain plus epithelial OXTR gain are associated with a “PGR mRNA-positive but functionally resistant” state. The OXTR/INHBA compartment assignment is based on GSE173682 only; this is a single-cohort schematic. Schematic created with matplotlib.

The coexistence of PGR mRNA that did not differ between PIS and PS lesions and a resistant phenotype is not unprecedented. ARID1A loss reduces estrogen-induced PGR expression and is common in early endometrioid EC [9], and PGR isoform imbalance or downstream epigenetic silencing can produce resistance without PGR negativity [7,11]. Our data extend this concept by showing that the resistant state is not confined to the tumor-cell compartment: epithelial GABRP loss, stromal INHBA gain and epithelial/proliferative OXTR gain can coexist with PGR mRNA positivity. This compartment-level view may explain why bulk PGR measurement has limited predictive value and why PGR mRNA-positive tumors can be biologically heterogeneous.

GABRP is a compelling candidate for the epithelial component. In the endometrium, GABRP is regulated by HOXA10 and progesterone and is associated with epithelial differentiation [15]. In our data, GABRP correlated with PGR and ESR1, was grade-associated (ANOVA P = 0.031; EPCAM-adjusted P = 0.003), and was lower in tumors than normal endometrium in GSE17025 (P < 0.001); the TCGA tumor–normal difference was not significant (P = 0.16). In GSE17025, the difference persisted after adjustment for epithelial markers and ESR1/PGR (β = −2.31, P = 0.0057), although it attenuated from −3.16, indicating a partial differentiation/hormone-receptor contribution rather than a pure artifact. The EPCAM-adjusted model argues against a simple dilution effect (Supplementary Table S2j). GABRP has been linked to therapy resistance in pancreatic cancer [16], and GABA-A receptor π subunits can activate ERK through a G-protein-dependent pathway [19], providing a potential mechanism by which GABRP loss could reshape epithelial signaling. Whether GABRP loss is a cause or consequence of dedifferentiation remains to be tested; our data are associational.

Mechanistically, GABA-A receptor π subunits can form channels that stimulate ERK through a G-protein-dependent pathway [19], and GABRP has been linked to therapy resistance in pancreatic cancer [16]. One testable prediction is that GABRP loss relieves a GABAergic brake on ERK or other differentiation-associated pathways, allowing a more plastic, therapy-resistant epithelial state. Alternative explanations include GABRP loss as a consequence of dedifferentiation, or as a marker of a specific epithelial subpopulation rather than a causal driver. Distinguishing these possibilities will require perturbation experiments in endometrial organoids or cell lines, which are beyond the scope of this public-data study.

The stromal INHBA signal adds a microenvironmental dimension. Activin A is a TGF-β superfamily ligand with roles in reproductive biology and stromal remodeling [23]. INHBA was expressed predominantly in fibroblasts and smooth muscle cells/pericytes, and it was gained in PIS lesions; the tumor–normal comparison did not reach significance (P = 0.15) and was underpowered. This pattern does not support INHBA as a tumor-initiation gene but is consistent with a resistance-associated microenvironmental signal, possibly through CAF activation and ECM remodeling. OXTR, in contrast, was highest in epithelial and proliferating cells; its gain in PIS and in MPA-resistant cells suggests an epithelial bypass or compensatory program. Oxytocin receptor expression is steroid-sensitive [22], and the dissociation between OXTR and PGR in TCGA indicates that the gain is not simply progesterone-driven.

OXTR and INHBA may act through distinct spatial routes. OXTR was enriched in epithelial and proliferating cells, consistent with an autocrine or juxtacrine response to oxytocin produced locally or systemically; oxytocin receptor expression is steroid-sensitive and can be modulated by the hormonal milieu [22]. INHBA, by contrast, was predominantly stromal. Activin A is a TGF-β superfamily ligand that regulates stromal remodeling and epithelial–mesenchymal communication [23,25], and its gain in fibroblasts and smooth muscle cells is consistent with a CAF-like program that could reinforce resistance through ECM deposition and paracrine signals [26]. This division of labor—epithelial GABRP/OXTR and stromal INHBA—was resolved in GSE173682 and was not reproduced in GSE251923 for OXTR/INHBA; it therefore remains a single-cohort, tissue-level hypothesis rather than a validated compartment model.

The clinical implication is that PGR immunohistochemistry alone may not capture the full resistance state. A GABRP/OXTR/INHBA-based index is a hypothesis, not a validated biomarker: the discovery cohort is small, the leave-one-out separation is over-optimistic (Supplementary Fig. S1), and there is no external PIS/PS cohort. The index cannot be used to identify patients at this stage. Practical translation would require a quantitative assay compatible with diagnostic biopsies—for example, RNAscope or a multiplex immunohistochemistry panel for GABRP, OXTR and INHBA—and a prospective cohort with protocol-defined progestin response. Such a study should also test whether the index adds value beyond PGR, grade and imaging, and whether it remains informative in the PGR-low subgroup.

Beyond the reproductive setting, the GABRP–OXTR/INHBA axis may be relevant to other hormone-dependent epithelial cancers. GABRP has been reported as a prognostic marker in lung squamous cell carcinoma [17] and oesophageal cancer [18], and activin A signaling is a general regulator of stromal remodeling [23]. Whether the same compartment logic applies outside the endometrium is unknown, but it is testable with the same single-cell and bulk strategies.

GABRP is also a GABA-A receptor subunit, and GABA-A receptors are the principal targets of propofol and volatile anesthetics [21]. This raises the possibility that anesthetic exposure could interact with GABRP-dependent epithelial programs. However, our structural analysis of the AlphaFold GABRP monomer did not identify a credible propofol-binding pocket (best docking score −4.9 kcal/mol; no PLIP interactions), and the canonical propofol site is formed at subunit interfaces in heteromeric GABA-A receptors. We therefore restrict the anesthetic link to the receptor-family level and do not claim GABRP–propofol binding. This distinction is important for avoiding overinterpretation.

A recent study identified an OLR1/FOXM1/FGF19 epithelial–fibroblast feedback loop that promotes progesterone resistance in EC [11]. Our INHBA signal is conceptually parallel: both place the stroma in the causal neighborhood of resistance, and both argue that epithelial-only biomarkers are incomplete. The two models are not mutually exclusive; INHBA/activin A and OLR1/FGF19 could represent partially overlapping CAF programs, and testing their independence will require spatial co-localization and perturbation experiments. Similarly, the epithelial GABRP/OXTR arm may intersect with lipid or metabolic pathways that have been implicated in resistance [11], but our bulk and single-cell data cannot resolve pathway directionality.

### What this study does not show

This is a public-data, associational study. We did not perform GABRP/OXTR/INHBA perturbation, organoid or xenograft experiments; we did not measure progesterone response directly; we did not assess PGR protein or IHC; and we did not validate the index in an external PIS/PS cohort. The model should therefore be read as a testable framework, not a mechanistic or clinical conclusion.

### Limitations

First, the discovery cohort (GSE201926) contains only 12 endometrial lesions (4 EEC and 8 EAH); the public matrix has 6 PIS/6 PS, whereas the original study reported 7/7, and the labels are derived from a single study. There is no external PIS/PS cohort, and the index’s AUC is exploratory. Nested LOOCV with feature selection inside each fold was not performed; the index is descriptive and in-sample. The TCGA tumor–normal comparison was underpowered (24 normals; P = 0.16), and the grade pairwise comparison did not survive BH correction (q = 0.075); GSE17025 provided the robust tumor–normal evidence. Second, GSE173682 contains 11 gynecologic tumors but no normal endometrial controls, and its GABRP detection rate (6.3%) is lower than that of GSE251923 (28.3%), which may reflect platform, dissociation and sequencing-depth differences; these were not directly tested; the epithelial enrichment, not the absolute percentage, is the robust observation. GSE17025 normal samples span cycle phases; adjustment for epithelial markers and ESR1/PGR attenuated but did not eliminate the GABRP tumor–normal difference. Third, the cell-line GABRP effect was small (−0.25; P = 0.096), and OXTR was the most robust cell-line signal. Fourth, all analyses are based on public data and are associational; no wet-lab validation was performed. Fifth, the PGR comparison uses bulk and cell-line data; PGR protein-level heterogeneity was not assessed. Finally, the structural analysis was negative and does not support a specific GABRP–propofol interaction.

## Conclusion

GABRP loss, together with OXTR/INHBA gain, marks a functional-resistance-associated state in endometrial lesions in which PGR mRNA did not differ between PIS and PS lesions. The model provides a testable framework for understanding why some PGR-positive patients fail progestin therapy and for developing compartment-aware biomarkers. Independent clinical cohorts and functional experiments are needed before clinical translation.

## Methods

### Data sources

GSE201926 (6 PIS vs 6 PS endometrial lesions; 4 EEC and 8 EAH; RNA-seq) [24] was used for discovery. TCGA-UCEC (176 tumors and 24 adjacent normal samples; RNA-seq) was obtained from UCSC Xena. GSE17025 (91 stage I EC and 11 normal/atrophic endometria; GPL570) and GSE121367 (3 Ishikawa and 3 IshikawaPR cells; GPL13497) were used as supportive cohorts. GSE173682 (11 gynecologic tumors; scRNA-seq) and GSE251923 (2 EC; scRNA-seq) were used for localization. All data are publicly available; no new human subjects were recruited.

### Differential expression

GSE201926 counts were filtered to genes with total count ≥10 and analyzed with DESeq2/PyDESeq2 (design ∼group; PIS vs PS) [27,28]. Genes with adjusted P < 0.05 were considered significant; log2 fold changes were reported. For descriptive statistics, log2 CPM was calculated and compared with two-sided Welch t-tests.

### TCGA analysis

TCGA-UCEC log2 TPM and clinical data were downloaded from the UCSC Xena TCGA Pan-Cancer (PANCAN) hub (https://xenabrowser.net/) and the GDC; no additional batch correction was applied. Tumors were samples ending in “-01”; adjacent normals ended in “-11”. Spearman correlations were used for GABRP/OXTR/INHBA versus PGR/ESR1/EPCAM. Grade was extracted from the clinical annotation; one-way ANOVA was used for G1/G2/G3 comparisons. EPCAM-adjusted models were fitted by ordinary least squares (GABRP ∼ grade + EPCAM), and partial Spearman correlations controlled for EPCAM by rank residualization. The GABRP-low/PGR-high subgroup was defined by the bottom and top tertiles, respectively.

### GSE17025 and GSE121367

GSE17025 series matrix values were log2-transformed and mapped from GPL570 probes to gene symbols using the platform table; for genes with multiple probes, the probe with the highest mean expression was used. Tumors were histology endometrioid or serous; normal samples were atrophic, inactive, secretory, or cystic atrophy. GABRP tumor–normal models were adjusted for EPCAM or an epithelial score (EPCAM/KRT8/KRT18/KRT19) and for ESR1/PGR. GSE121367 probes were mapped using GPL13497 (GABRP A_23_P328545; OXTR A_33_P3413741; INHBA A_23_P122924; PGR A_23_P138938/A_32_P49199); multiple PGR probes were averaged. Two-sided Welch t-tests were used.

### Single-cell analysis

For GSE173682 [29], 10x matrices were loaded per sample, cells with <200 genes or >20% mitochondrial reads were removed, and data were normalized (10,000 counts per cell) and log-transformed. Highly variable genes (n = 2,000) were selected with batch awareness; PCA (30 components) was followed by Harmony integration by sample [30,31]. Neighbors (15) and UMAP were computed, and Leiden clustering (resolution 0.8) was performed. Clusters were annotated by mean scores of canonical markers (epithelial, fibroblast, endothelial, T/NK, B/plasma, myeloid, mast, smooth muscle/pericyte, proliferating). Target gene expression was computed on log-normalized data, and donor-level epithelial versus non-epithelial differences were tested with two-sided Wilcoxon signed-rank tests (n = 11 donors). An endometrial-only sensitivity analysis (5 tumors) used the same donor-level approach. Per-sample QC metrics and GABRP/OXTR/INHBA detection rates are reported in Supplementary Tables S4e–S4i. GSE251923 was processed similarly for sensitivity.

### Composite index and cross-validation

The index was defined as z(GABRP) − z(OXTR) − z(INHBA) using log2 CPM in GSE201926. Leave-one-out cross-validation with logistic regression was used as a supplementary sensitivity analysis; the resulting AUC is reported as exploratory and is not a diagnostic performance estimate. Correlation between the index and PGR was assessed by Spearman correlation.

### Structural analysis

The AlphaFold GABRP model (UniProt O00591; AF-O00591-F1-model_v6) was analyzed with P2Rank 2.5.1. Propofol (PubChem CID 4943) was docked with smina 2020.12.10 (exhaustiveness 32; box centered on the top-ranked pocket), and interactions were analyzed with PLIP 3.0.1. Docking was used only as a structural feasibility check, not as evidence of binding. Docking scores and interaction calls are provided in Supplementary Table S6.

### Statistics

Two-sided tests were used throughout. P < 0.05 was considered significant; adjusted P values are reported for differential expression. No correction was applied to the exploratory score analysis. Analyses were performed in Python 3.12 (pandas, scipy, scikit-learn, statsmodels, scanpy, PyDESeq2).

## Data and code availability

All datasets are public: GSE201926, GSE121367, GSE17025, GSE173682, GSE251923 (GEO) and TCGA-UCEC (UCSC Xena/GDC). Analysis code is archived at Zenodo (https://doi.org/10.5281/zenodo.24965535, version 1.0; concept DOI: https://doi.org/10.5281/zenodo.24965534) and provided as Supplementary Code. The processed tables are provided as Supplementary Tables S1–S6.

## Ethics

This study used only publicly available, de-identified data; no ethical approval or informed consent was required.

## Declarations

## Author contributions

B.M. and L.L. conceived the study. B.M. developed the methodology, performed the formal analysis and visualization, and wrote the original draft. M.L. contributed to software and formal analysis. M.Y. and Q.W. contributed to data curation and validation. Z.Z. contributed to data curation and visualization. W.S. contributed to resources and investigation. C.X. contributed to supervision and resources. L.L. supervised the project, acquired funding, and revised the manuscript critically. All authors read and approved the final manuscript.

## Acknowledgements

The authors thank the investigators who generated and shared the public datasets used here.

## Use of artificial intelligence

The authors used an AI assistant based on DeepSeek models (DeepSeek Harness) for code generation, figure scripting, language editing, and consistency checking. The authors reviewed and revised all text, analyses, and interpretations and take full responsibility for them. No AI-generated data or images were used.

---

**Supplementary Figure S1 Sensitivity analysis of the composite index a**, Leave-one-out cross-validated ROC curve for the composite index (AUC = 1.00; n = 12; in-sample, with feature selection performed on all 12 samples; not a diagnostic performance estimate). **b**, Bootstrap distribution of the AUC (1,000 resamples); all values were 1.00, reflecting complete in-sample separation rather than precision. **c**, Index versus EPCAM expression in GSE201926 (Spearman ρ = 0.34, P = 0.28), showing that the index is not simply an epithelial-content proxy. **d**, Index by PGR tertile (low/mid/high; n = 4 per group), showing that the index is not a monotonic readout of PGR. This figure is supplementary and does not support clinical use.

**Supplementary Figure S2 Per-donor epithelial vs non-epithelial expression a–c**, Paired donor values for GABRP, OXTR and INHBA (n = 11 donors; epithelial, colored; non-epithelial, gray); two-sided Wilcoxon P values are shown. **d**, Per-donor difference (epithelial − non-epithelial); boxplots show median and IQR, dots are individual donors. Source data are provided in Supplementary Tables S4c and S4d.

## General notes

- All boxplots: center line, median; box, IQR; whiskers, 1.5 × IQR; dots, individual samples.
- Color convention: red = case / tumor / PIS / resistant; blue = control / normal / PS / parental; purple = adjusted or alternative parameterization.
- Two-sided tests were used throughout; exact P values are in the figures and Supplementary Tables.
- n refers to biological samples (patients, tumors or cell lines), not technical replicates.
- Source data for each panel are provided in Supplementary Tables S1–S6 and in the Source Data file.

