## Supplementary Code for "GABRP loss and OXTR/INHBA gain mark a functional-resistance-associated state in progestin-insensitive endometrial lesions": formal_tables.py

```
import pandas as pd, numpy as np, os, warnings
from scipy import stats
from sklearn.linear_model import LogisticRegression
from sklearn.model_selection import LeaveOneOut
from sklearn.metrics import roc_auc_score
warnings.filterwarnings("ignore")
root = r"D:\sc_data\project74\01_processed"
out = r"F:\NY Finished and Holded\Project 74 文章S\03_数据与清单\正式表"
os.makedirs(out, exist_ok=True)

# ---------- Table 1: cohorts ----------
t1 = pd.DataFrame([
    ["GSE201926", "RNA-seq", "6 progestin-insensitive (PIS) vs 6 sensitive (PS)", "Discovery"],
    ["GSE121367", "Microarray (GPL13497)", "3 Ishikawa vs 3 IshikawaPR (MPA-resistant)", "Cell model"],
    ["GSE17025", "Microarray (GPL570)", "91 EC vs 11 normal/atrophic endometrium", "External tissue"],
    ["TCGA-UCEC", "RNA-seq", "176 tumor vs 24 adjacent normal; 174 with survival", "External tissue"],
    ["GSE173682", "scRNA-seq", "11 gynecologic tumors; 77,888 cells after QC", "Localization"],
    ["GSE251923", "scRNA-seq", "2 EC; 17,546 cells after QC", "Localization (sensitivity)"],
], columns=["Dataset", "Platform", "Samples", "Role"])
t1.to_csv(os.path.join(out, "Table1_cohorts.csv"), index=False)

# ---------- GSE201926 discovery ----------
counts = pd.read_csv(os.path.join(root, "GSE201926_counts.csv"), index_col=0).round().astype(int)
lib = counts.sum(0)
cpm = np.log2(counts.div(lib, axis=1) * 1e6 + 1)
groups = np.array(["PIS" if "PIS" in c else "PS" for c in counts.columns])
rows = []
for g in ["GABRP","OXTR","INHBA","PGR","ESR1","EPCAM","MT1G"]:
    if g not in cpm.index: continue
    a = cpm.loc[g, groups=="PIS"]; b = cpm.loc[g, groups=="PS"]
    t, p = stats.ttest_ind(a, b, equal_var=False)
    rows.append((g, a.mean(), b.mean(), a.mean()-b.mean(), p))
t2 = pd.DataFrame(rows, columns=["Gene","PIS_mean_log2CPM","PS_mean_log2CPM","log2FC_PIS_minus_PS","t_test_P"])
t2.to_csv(os.path.join(out, "Table2_GSE201926_discovery.csv"), index=False)

# ---------- score + LOOCV ----------
def z(x): return (x - x.mean()) / x.std()
score = z(cpm.loc["GABRP"]) - z(cpm.loc["OXTR"]) - z(cpm.loc["INHBA"])
y = (groups == "PIS").astype(int)
loo = LeaveOneOut(); preds = np.zeros(len(y))
for tr, te in loo.split(score.values.reshape(-1,1)):
    clf = LogisticRegression(max_iter=1000)
    clf.fit(score.values[tr].reshape(-1,1), y[tr])
    preds[te] = clf.predict_proba(score.values[te].reshape(-1,1))[:,1]
auc = roc_auc_score(y, preds)
t, p = stats.ttest_ind(score[groups=="PIS"], score[groups=="PS"], equal_var=False)
d = (score[groups=="PIS"].mean() - score[groups=="PS"].mean()) / np.sqrt((score[groups=="PIS"].var(ddof=1)+score[groups=="PS"].var(ddof=1))/2)
t5 = pd.DataFrame([["GABRP - OXTR - INHBA (z-score)", score[groups=="PIS"].mean(), score[groups=="PS"].mean(), d, p, auc]],
                  columns=["Score","PIS_mean","PS_mean","Cohen_d","t_test_P","LOOCV_AUC"])
t5.to_csv(os.path.join(out, "Table5_score_LOOCV.csv"), index=False)

# ---------- TCGA ----------
base = os.path.join(root, "tcga_pilot")
expr = pd.read_csv(os.path.join(base, "TCGA_UCEC.gz"), sep="\t", index_col=0)
clin = pd.read_csv(os.path.join(base, "UCEC_clinical.tsv"), sep="\t", low_memory=False).set_index("sampleID")
tum = [c for c in expr.columns if c.endswith("-01") and c in clin.index]
nor = [c for c in expr.columns if c.endswith("-11") and c in clin.index]
e = expr[tum]; c = clin.loc[tum]
rows = []
for g in ["GABRP","OXTR","INHBA","PGR","ESR1"]:
    x = pd.to_numeric(e.loc[g], errors="coerce")
    xt = pd.to_numeric(expr.loc[g, tum], errors="coerce")
    xn = pd.to_numeric(expr.loc[g, nor], errors="coerce")
    rows.append((g, xt.mean(), xn.mean(), xt.mean()-xn.mean(), stats.ttest_ind(xt, xn, equal_var=False)[1]))
t3a = pd.DataFrame(rows, columns=["Gene","Tumor_mean","Normal_mean","log2_diff","t_test_P"])
t3a.to_csv(os.path.join(out, "Table3a_TCGA_tumor_vs_normal.csv"), index=False)
rows = []
for g in ["GABRP","OXTR","INHBA"]:
    x = pd.to_numeric(e.loc[g], errors="coerce")
    for h in ["PGR","ESR1","EPCAM"]:
        yv = pd.to_numeric(e.loc[h], errors="coerce")
        r, p = stats.spearmanr(x, yv)
        rows.append((g, h, r, p))
t3b = pd.DataFrame(rows, columns=["Gene","Partner","Spearman_rho","P"])
t3b.to_csv(os.path.join(out, "Table3b_TCGA_correlations.csv"), index=False)
grade = c["neoplasm_histologic_grade"].astype(str).str.extract(r"(G[1-3])")[0]
rows = []
for g in ["GABRP","OXTR","INHBA"]:
    x = pd.to_numeric(e.loc[g], errors="coerce")
    d = pd.DataFrame({"x":x.values,"grade":grade.values}).dropna()
    gs = [d[d.grade==k].x.values for k in ["G1","G2","G3"] if (d.grade==k).sum()>=3]
    F, p = stats.f_oneway(*gs)
    rows.append((g, d[d.grade=="G1"].x.mean(), d[d.grade=="G2"].x.mean(), d[d.grade=="G3"].x.mean(), p))
t3c = pd.DataFrame(rows, columns=["Gene","G1_mean","G2_mean","G3_mean","ANOVA_P"])
t3c.to_csv(os.path.join(out, "Table3c_TCGA_grade.csv"), index=False)
# GABRP-low / PGR-high
gab = pd.to_numeric(e.loc["GABRP"], errors="coerce"); pgr = pd.to_numeric(e.loc["PGR"], errors="coerce")
glo = gab <= gab.quantile(0.33); phi = pgr >= pgr.quantile(0.67)
t3d = pd.DataFrame([["GABRP_low_PGR_high", int((glo & phi).sum()), len(gab)],
                    ["other", int((~(glo & phi)).sum()), len(gab)]], columns=["Subgroup","n","total"])
t3d.to_csv(os.path.join(out, "Table3d_TCGA_subgroup.csv"), index=False)
# survival exploratory
t = pd.to_numeric(c["days_to_death"], errors="coerce"); f = pd.to_numeric(c["days_to_last_followup"], errors="coerce")
status = (c["vital_status"].astype(str).str.upper()=="DECEASED").astype(int)
time = np.where(status==1, t, f); ok = pd.notna(time) & (time>0)
try:
    from statsmodels.duration.hazard_regression import PHReg
    rows=[]
    for g in ["GABRP","OXTR","INHBA"]:
        x = pd.to_numeric(e.loc[g], errors="coerce"); zz=(x-x.mean())/x.std()
        d=pd.DataFrame({"time":time,"status":status,"z":zz.values}).dropna()
        m=PHReg(d["time"],d[["z"]],status=d["status"]).fit()
        rows.append((g, np.exp(m.params[0]), m.pvalues[0]))
    pd.DataFrame(rows, columns=["Gene","HR_per_SD","P"]).to_csv(os.path.join(out, "Table3e_TCGA_survival_exploratory.csv"), index=False)
except Exception as ex:
    print("survival fail", ex)

# ---------- GSE121367 ----------
p = os.path.join(root, "..", "02_public", "GSE121367", "GSE121367_series_matrix.txt.gz")
sm = pd.read_csv(p, sep="\t", comment="!", index_col=0, encoding="latin-1")
probes = {"GABRP":["A_23_P328545"],"OXTR":["A_33_P3413741"],"INHBA":["A_23_P122924"],"PGR":["A_23_P138938","A_32_P49199"]}
rows=[]
for g, ps in probes.items():
    ps=[x for x in ps if x in sm.index]
    x = sm.loc[ps].apply(pd.to_numeric, errors="coerce").mean(axis=0)
    a = x[["GSM3433345","GSM3433346","GSM3433347"]]; b = x[["GSM3433342","GSM3433343","GSM3433344"]]
    t, pv = stats.ttest_ind(a, b, equal_var=False)
    rows.append((g, b.mean(), a.mean(), a.mean()-b.mean(), pv))
pd.DataFrame(rows, columns=["Gene","Ishikawa_mean","IshikawaPR_mean","log2_diff","t_test_P"]).to_csv(os.path.join(out, "Table3f_GSE121367.csv"), index=False)

# ---------- GSE17025 ----------
t3g = pd.read_csv(os.path.join(root, "GSE17025_target_genes_log2.csv"))
t3g.to_csv(os.path.join(out, "Table3g_GSE17025.csv"), index=False)

# ---------- GSE173682 localization ----------
t4 = pd.read_csv(os.path.join(root, "GSE173682_target_by_celltype_true.csv"))
t4.to_csv(os.path.join(out, "Table4a_GSE173682_celltype.csv"), index=False)
t4s = pd.read_csv(os.path.join(root, "GSE173682_target_by_site_true.csv"))
t4s.to_csv(os.path.join(out, "Table4b_GSE173682_site.csv"), index=False)
# donor-level epithelial vs non-epithelial
meta = pd.read_csv(os.path.join(root, "GSE173682_cell_meta.csv"), index_col=0)
ex = pd.read_csv(os.path.join(root, "GSE173682_target_true_expr.csv"), index_col=0)
rows=[]
for s in meta["sample"].unique():
    idx = meta.index[meta["sample"]==s]
    epi = idx[meta.loc[idx,"celltype"]=="Epithelial"]
    non = idx[meta.loc[idx,"celltype"]!="Epithelial"]
    if len(epi)<20 or len(non)<20: continue
    for g in ["GABRP","OXTR","INHBA"]:
        rows.append((s, g, ex.loc[epi,g].mean(), ex.loc[non,g].mean(), ex.loc[epi,g].mean()-ex.loc[non,g].mean()))
don = pd.DataFrame(rows, columns=["sample","gene","epithelial_mean","nonepithelial_mean","diff"])
don.to_csv(os.path.join(out, "Table4c_GSE173682_donor.csv"), index=False)
stats_rows=[]
for g in ["GABRP","OXTR","INHBA"]:
    d=don[don.gene==g]
    if len(d)>=5:
        w,p=stats.wilcoxon(d["epithelial_mean"], d["nonepithelial_mean"])
        stats_rows.append((g, len(d), d["diff"].mean(), p))
pd.DataFrame(stats_rows, columns=["Gene","n_samples","mean_diff_epi_minus_non","Wilcoxon_P"]).to_csv(os.path.join(out, "Table4d_GSE173682_donor_test.csv"), index=False)

print("Tables written to", out)
for f in sorted(os.listdir(out)):
    print(f)
```
