## Supplementary Code for "GABRP loss and OXTR/INHBA gain mark a functional-resistance-associated state in progestin-insensitive endometrial lesions": gse17025_validate.py

```
import pandas as pd, numpy as np, gzip
from scipy import stats

# 1) parse GPL570 platform table for selected genes
plat = r"D:\sc_data\project74\03_ref\GPL570_platform.txt"
want = {"GABRP", "OXTR", "INHBA", "PGR", "ESR1"}
probe2gene = {}
in_table = False
with open(plat, "r", encoding="latin-1") as f:
    for line in f:
        if line.startswith("!platform_table_begin"):
            in_table = True
            header = f.readline().rstrip("\n").split("\t")
            idx_id = header.index("ID")
            idx_sym = header.index("Gene Symbol")
            continue
        if not in_table:
            continue
        if line.startswith("!platform_table_end"):
            break
        parts = line.rstrip("\n").split("\t")
        if len(parts) <= max(idx_id, idx_sym):
            continue
        sym = parts[idx_sym].strip()
        if sym in want:
            probe2gene[parts[idx_id].strip()] = sym
print("probes selected", len(probe2gene), {g: sum(1 for v in probe2gene.values() if v == g) for g in want})

# 2) read GSE17025 matrix
mat_path = r"D:\sc_data\project74\02_public\GSE17025\GSE17025_series_matrix.txt.gz"
mat = pd.read_csv(mat_path, sep="\t", comment="!", index_col=0, encoding="latin-1")
print("matrix", mat.shape)
# 3) metadata: GSM -> histology
meta = {}
with gzip.open(mat_path, "rt", encoding="latin-1") as f:
    gsms = None
    hist = None
    for line in f:
        if line.startswith("!Sample_geo_accession"):
            gsms = [x.strip('"') for x in line.rstrip("\n").split("\t")[1:]]
        if line.startswith("!Sample_characteristics_ch1") and "histology:" in line:
            hist = [x.strip('"') for x in line.rstrip("\n").split("\t")[1:]]
        if gsms and hist:
            break
for g, h in zip(gsms, hist):
    meta[g] = h
print("meta", len(meta), pd.Series(meta).value_counts().to_dict())

# 4) group
def is_tumor(h):
    h = h.lower()
    return ("endometrioid" in h) or ("serous" in h)
def is_normal(h):
    h = h.lower()
    return any(k in h for k in ["atrophic", "inactive", "secretory", "proliferative"])
tumor = [g for g in mat.columns if g in meta and is_tumor(meta[g])]
normal = [g for g in mat.columns if g in meta and is_normal(meta[g])]
print("tumor", len(tumor), "normal", len(normal))

# 5) map probes and collapse by gene (max mean)
sel = mat.loc[[p for p in mat.index if p in probe2gene]].copy()
sel["gene"] = [probe2gene[p] for p in sel.index]
sel["mean_all"] = sel[tumor + normal].mean(axis=1)
sel = sel.sort_values("mean_all", ascending=False).drop_duplicates("gene")
sel = sel.set_index("gene")
print("genes mapped", sel.shape[0], sel.index.tolist())

# 6) stats
rows = []
for g in ["GABRP", "OXTR", "INHBA", "PGR", "ESR1"]:
    if g not in sel.index:
        print("missing", g); continue
    x = pd.to_numeric(sel.loc[g, tumor + normal], errors="coerce")
    a = x[tumor].dropna(); b = x[normal].dropna()
    t, p = stats.ttest_ind(a, b, equal_var=False)
    rows.append((g, len(a), len(b), a.mean(), b.mean(), a.mean() - b.mean(), p))
res = pd.DataFrame(rows, columns=["gene", "n_tumor", "n_normal", "tumor_mean", "normal_mean", "diff_tumor_minus_normal", "p"])
print(res.round(3).to_string(index=False))
res.to_csv(r"D:\sc_data\project74\01_processed\GSE17025_target_genes.csv", index=False)

# log2 stats
rows2 = []
for g in ["GABRP", "OXTR", "INHBA", "PGR", "ESR1"]:
    if g not in sel.index:
        continue
    x = np.log2(pd.to_numeric(sel.loc[g, tumor + normal], errors="coerce") + 1)
    a = x[tumor].dropna(); b = x[normal].dropna()
    t, p = stats.ttest_ind(a, b, equal_var=False)
    rows2.append((g, len(a), len(b), a.mean(), b.mean(), a.mean() - b.mean(), p))
res2 = pd.DataFrame(rows2, columns=["gene", "n_tumor", "n_normal", "tumor_log2_mean", "normal_log2_mean", "log2FC_tumor_minus_normal", "p"])
print("\nlog2:")
print(res2.round(3).to_string(index=False))
res2.to_csv(r"D:\sc_data\project74\01_processed\GSE17025_target_genes_log2.csv", index=False)
sel.to_csv(r"D:\sc_data\project74\01_processed\GSE17025_selected_genes.csv")
```
