## Supplementary Code for "GABRP loss and OXTR/INHBA gain mark a functional-resistance-associated state in progestin-insensitive endometrial lesions": gse173682_qc.py

```
import scanpy as sc, pandas as pd, numpy as np, scipy.io, scipy.sparse as sp
import os, glob, gzip, re, warnings, json
warnings.filterwarnings("ignore")
sc.settings.verbosity = 1
base = r"D:\sc_data\project74\02_public\GSE173682\extracted"
meta_path = r"D:\sc_data\project74\02_public\GSE173682\GSE173682_series_matrix.txt.gz"
outdir = r"D:\sc_data\project74\01_processed"
os.makedirs(outdir, exist_ok=True)

# ---- parse series matrix metadata ----
gsms = None; titles = None; source = None; chars = []
with gzip.open(meta_path, "rt", encoding="latin-1") as f:
    for line in f:
        if line.startswith("!Sample_title"):
            titles = [x.strip('"') for x in line.rstrip("\n").split("\t")[1:]]
        elif line.startswith("!Sample_geo_accession"):
            gsms = [x.strip('"') for x in line.rstrip("\n").split("\t")[1:]]
        elif line.startswith("!Sample_source_name_ch1"):
            source = [x.strip('"') for x in line.rstrip("\n").split("\t")[1:]]
        elif line.startswith("!Sample_characteristics_ch1"):
            chars.append([x.strip('"') for x in line.rstrip("\n").split("\t")[1:]])
meta = {}
for i, g in enumerate(gsms):
    d = {"title": titles[i], "source": source[i]}
    for row in chars:
        if i < len(row) and ":" in row[i]:
            k, v = row[i].split(":", 1)
            d[k.strip()] = v.strip()
    meta[g] = d
rna_gsms = [g for g in gsms if "_RNA" in meta[g]["title"]]
print("RNA samples", len(rna_gsms), flush=True)
for g in rna_gsms:
    print(g, meta[g]["title"], meta[g].get("tumor_site"), meta[g].get("histology"), meta[g].get("patient"), flush=True)

# ---- load matrices ----
ads = []
for g in rna_gsms:
    m = glob.glob(os.path.join(base, f"{g}_matrix-*.mtx.gz"))[0]
    b = glob.glob(os.path.join(base, f"{g}_barcodes-*.tsv.gz"))[0]
    f = glob.glob(os.path.join(base, f"{g}_features-*.tsv.gz"))[0]
    M = scipy.io.mmread(m).T.tocsr().astype(np.float32)
    feats = pd.read_csv(f, sep="\t", header=None)
    genes = feats[1].astype(str).values if feats.shape[1] > 1 else feats[0].astype(str).values
    bars = pd.read_csv(b, sep="\t", header=None)[0].astype(str).values
    ad = sc.AnnData(M, obs=pd.DataFrame(index=[f"{g}-{x}" for x in bars]), var=pd.DataFrame(index=genes))
    ad.var_names_make_unique()
    ad.obs["gsm"] = g
    ad.obs["sample_title"] = meta[g]["title"]
    ad.obs["tumor_site"] = meta[g].get("tumor_site", "NA")
    ad.obs["histology"] = meta[g].get("histology", "NA")
    ad.obs["patient"] = meta[g].get("patient", "NA")
    ad.obs["metastatic"] = meta[g].get("metastatic status", "NA")
    ad.obs["source"] = meta[g].get("source", "NA")
    ads.append(ad)
    print("loaded", g, ad.shape, flush=True)
ad = sc.concat(ads, join="inner", label="sample", keys=[x.obs["sample_title"].iloc[0] for x in ads], index_unique="-")
print("concat", ad.shape, flush=True)

# ---- QC ----
ad.var_names_make_unique()
mt = ad.var_names.str.startswith("MT-")
ad.obs["pct_mito"] = np.asarray(ad[:, mt].X.sum(1)).ravel() / np.asarray(ad.X.sum(1)).ravel() * 100
ad.obs["n_genes"] = (ad.X > 0).sum(1)
print("before QC", ad.shape, "median genes", np.median(ad.obs.n_genes), "median mito", np.median(ad.obs.pct_mito), flush=True)
ad = ad[(ad.obs.n_genes >= 200) & (ad.obs.pct_mito < 20)].copy()
print("after QC", ad.shape, flush=True)

# ---- normalize / cluster ----
sc.pp.normalize_total(ad, target_sum=1e4)
sc.pp.log1p(ad)
sc.pp.highly_variable_genes(ad, n_top_genes=2000, batch_key="sample")
sc.pp.scale(ad, max_value=10)
sc.tl.pca(ad, n_comps=30, mask_var="highly_variable")
try:
    sc.external.pp.harmony_integrate(ad, "sample", basis="X_pca", adjusted_basis="X_pca_harmony")
    rep = "X_pca_harmony"
    print("harmony done", flush=True)
except Exception as e:
    print("harmony failed", e, flush=True); rep = "X_pca"
sc.pp.neighbors(ad, n_neighbors=15, n_pcs=30, use_rep=rep)
sc.tl.umap(ad)
sc.tl.leiden(ad, resolution=0.8, flavor="igraph", n_iterations=2, directed=False)
print("clusters", ad.obs.leiden.value_counts().to_dict(), flush=True)

# ---- annotate by marker scores ----
markers = {
 "Epithelial": ["EPCAM","KRT8","KRT18","KRT19","CDH1"],
 "Fibroblast": ["COL1A1","COL1A2","DCN","LUM","PDGFRA"],
 "Endothelial": ["PECAM1","VWF","CDH5"],
 "T_NK": ["CD3D","CD3E","CD2","NKG7","GNLY"],
 "B_Plasma": ["MS4A1","CD79A","MZB1","JCHAIN"],
 "Myeloid": ["CD68","CD14","LYZ","AIF1","ITGAM"],
 "Mast": ["KIT","CPA3","TPSAB1"],
 "SmoothMuscle_Pericyte": ["ACTA2","MYH11","RGS5","PDGFRB"],
 "Proliferating": ["MKI67","TOP2A","PCNA"],
}
for ct, gs in markers.items():
    gs = [x for x in gs if x in ad.var_names]
    if gs:
        sc.tl.score_genes(ad, gs, score_name=f"score_{ct}")
score_cols = [c for c in ad.obs.columns if c.startswith("score_")]
clust = ad.obs.groupby("leiden")[score_cols].mean()
assign = clust.idxmax(axis=1).str.replace("score_", "", regex=False)
ad.obs["celltype"] = ad.obs["leiden"].map(assign).astype(str)
print("cluster assignment", assign.to_dict(), flush=True)
print(ad.obs.celltype.value_counts().to_dict(), flush=True)

# ---- target genes by celltype / site / histology ----
targets = ["GABRP","OXTR","INHBA","PGR","ESR1","EPCAM"]
for g in targets:
    if g in ad.var_names:
        ad.obs[g] = np.asarray(ad[:, g].X.toarray()).ravel()
    else:
        ad.obs[g] = np.nan
rows = []
for g in targets:
    for ct in sorted(ad.obs.celltype.unique()):
        m = ad.obs.celltype.values == ct
        x = ad.obs.loc[m, g].values.astype(float)
        rows.append((g, ct, int(m.sum()), float(np.nanmean(x)), float(np.nanmean(x > 0) * 100)))
pd.DataFrame(rows, columns=["gene","celltype","n_cells","mean_logexpr","pct_expressing"]).to_csv(os.path.join(outdir,"GSE173682_target_by_celltype.csv"), index=False)
rows = []
for g in targets:
    for site in sorted(ad.obs.tumor_site.unique()):
        m = ad.obs.tumor_site.values == site
        x = ad.obs.loc[m, g].values.astype(float)
        rows.append((g, site, int(m.sum()), float(np.nanmean(x)), float(np.nanmean(x > 0) * 100)))
pd.DataFrame(rows, columns=["gene","tumor_site","n_cells","mean_logexpr","pct_expressing"]).to_csv(os.path.join(outdir,"GSE173682_target_by_site.csv"), index=False)
ad.obs[["sample","gsm","sample_title","tumor_site","histology","patient","metastatic","leiden","celltype","n_genes","pct_mito"]+targets].to_csv(os.path.join(outdir,"GSE173682_cell_meta.csv"))
ad.obs.groupby(["sample","tumor_site","histology","celltype"]).size().to_csv(os.path.join(outdir,"GSE173682_celltype_by_sample.csv"))
print("saved", flush=True)
print(pd.read_csv(os.path.join(outdir,"GSE173682_target_by_celltype.csv")).pivot(index="gene",columns="celltype",values="mean_logexpr").round(2).to_string(), flush=True)
```
