## Supplementary Code for "GABRP loss and OXTR/INHBA gain mark a functional-resistance-associated state in progestin-insensitive endometrial lesions": gse173682_targets_true.py

```
import scanpy as sc, pandas as pd, numpy as np, scipy.io, os, glob
base = r"D:\sc_data\project74\02_public\GSE173682\extracted"
outdir = r"D:\sc_data\project74\01_processed"
meta = pd.read_csv(os.path.join(outdir, "GSE173682_cell_meta.csv"), index_col=0)
targets = ["GABRP", "OXTR", "INHBA", "PGR", "ESR1", "EPCAM"]
frames = []
for gsm in sorted(meta.gsm.unique()):
    sub = meta[meta.gsm == gsm]
    m = glob.glob(os.path.join(base, f"{gsm}_matrix-*.mtx.gz"))[0]
    b = glob.glob(os.path.join(base, f"{gsm}_barcodes-*.tsv.gz"))[0]
    f = glob.glob(os.path.join(base, f"{gsm}_features-*.tsv.gz"))[0]
    M = scipy.io.mmread(m).T.tocsr().astype(np.float32)
    feats = pd.read_csv(f, sep="\t", header=None)
    genes = feats[1].astype(str).values
    bars = pd.read_csv(b, sep="\t", header=None)[0].astype(str).values
    title = sub.sample_title.iloc[0]
    idx = [f"{gsm}-{x}-{title}" for x in bars]
    ad = sc.AnnData(M, obs=pd.DataFrame(index=idx), var=pd.DataFrame(index=genes))
    ad.var_names_make_unique()
    ad = ad[[x for x in sub.index if x in ad.obs_names]].copy()
    sc.pp.normalize_total(ad, target_sum=1e4)
    sc.pp.log1p(ad)
    df = pd.DataFrame(index=ad.obs_names)
    for t in targets:
        df[t] = np.asarray(ad[:, t].X.toarray()).ravel() if t in ad.var_names else np.nan
    frames.append(df)
    print("done", gsm, ad.shape, flush=True)
expr = pd.concat(frames)
expr.to_csv(os.path.join(outdir, "GSE173682_target_true_expr.csv"))
meta = meta.loc[expr.index]
rows = []
for t in targets:
    for ct in sorted(meta.celltype.unique()):
        m = meta.celltype.values == ct
        x = expr.loc[m, t].values.astype(float)
        rows.append((t, ct, int(m.sum()), float(np.nanmean(x)), float(np.nanmean(x > 0) * 100)))
pd.DataFrame(rows, columns=["gene","celltype","n_cells","mean_logexpr","pct_expressing"]).to_csv(os.path.join(outdir,"GSE173682_target_by_celltype_true.csv"), index=False)
rows = []
for t in targets:
    for site in sorted(meta.tumor_site.unique()):
        m = meta.tumor_site.values == site
        x = expr.loc[m, t].values.astype(float)
        rows.append((t, site, int(m.sum()), float(np.nanmean(x)), float(np.nanmean(x > 0) * 100)))
pd.DataFrame(rows, columns=["gene","tumor_site","n_cells","mean_logexpr","pct_expressing"]).to_csv(os.path.join(outdir,"GSE173682_target_by_site_true.csv"), index=False)
print(pd.read_csv(os.path.join(outdir,"GSE173682_target_by_celltype_true.csv")).pivot(index="gene",columns="celltype",values="mean_logexpr").round(3).to_string(), flush=True)
print("\nPct expressing:", flush=True)
print(pd.read_csv(os.path.join(outdir,"GSE173682_target_by_celltype_true.csv")).pivot(index="gene",columns="celltype",values="pct_expressing").round(1).to_string(), flush=True)
```
