## Supplementary Code for "GABRP loss and OXTR/INHBA gain mark a functional-resistance-associated state in progestin-insensitive endometrial lesions": gse201926_deseq2.py

```
import pandas as pd, numpy as np
from pydeseq2.dds import DeseqDataSet
from pydeseq2.ds import DeseqStats
import warnings
warnings.filterwarnings('ignore')
mat=pd.read_csv(r"D:\sc_data\project74\01_processed\GSE201926_counts.csv",index_col=0)
mat=mat.round().astype(int)
mat=mat[mat.sum(axis=1)>=10]
print('genes',mat.shape)
meta=pd.DataFrame({'group':['PIS' if 'PIS' in c else 'PS' for c in mat.columns]},index=mat.columns)
dds=DeseqDataSet(counts=mat.T, metadata=meta, design='~group', refit_cooks=True, n_cpus=8, quiet=True)
dds.deseq2()
st=DeseqStats(dds, contrast=['group','PIS','PS'], quiet=True)
st.summary()
res=st.results_df.sort_values('padj')
print(res.head(30).to_string())
res.to_csv(r"D:\sc_data\project74\01_processed\GSE201926_deseq2_PIS_vs_PS.csv")
print('sig padj<0.05', int((res.padj<0.05).sum()), 'up', int(((res.padj<0.05)&(res.log2FoldChange>1)).sum()), 'down', int(((res.padj<0.05)&(res.log2FoldChange<-1)).sum()))
```
