## Supplementary Code for "GABRP loss and OXTR/INHBA gain mark a functional-resistance-associated state in progestin-insensitive endometrial lesions": gse201926_pilot.py

```
import pandas as pd, numpy as np, gzip, os, glob
from scipy import stats
base=r"D:\sc_data\project74\02_public\GSE201926\extracted"
files=sorted(glob.glob(os.path.join(base,'*.txt.gz')))
frames=[]
for f in files:
    name=os.path.basename(f).replace('GSM','').replace('.txt.gz','')
    d=pd.read_csv(f,sep='\t')
    # columns: gene_id, gene_name, sample
    val=d.columns[-1]
    d=d[['gene_name',val]].rename(columns={val:name})
    d=d.groupby('gene_name',as_index=False)[name].sum()
    frames.append(d.set_index('gene_name'))
mat=pd.concat(frames,axis=1).fillna(0)
print('matrix',mat.shape)
print(mat.columns.tolist())
# CPM
lib=mat.sum(axis=0)
cpm=mat.div(lib,axis=1)*1e6
log=np.log2(cpm+1)
groups=['PIS' if 'PIS' in c else 'PS' for c in mat.columns]
print(pd.Series(groups).value_counts().to_dict())
targets=['MT1F','MT1G','MT1H','MT1X','MT2A','MT1A','SLC30A1','SLC39A8','SLC39A10','MTF1','PGR','ESR1','EPCAM','VIM']
rows=[]
for g in targets:
    if g not in log.index: 
        print('missing',g); continue
    a=log.loc[g,[c for c,x in zip(mat.columns,groups) if x=='PIS']]
    b=log.loc[g,[c for c,x in zip(mat.columns,groups) if x=='PS']]
    t,p=stats.ttest_ind(a,b,equal_var=False)
    rows.append((g, a.mean()-b.mean(), a.mean(), b.mean(), p))
res=pd.DataFrame(rows,columns=['gene','log2_diff_PIS_minus_PS','PIS_mean','PS_mean','p'])
print(res.sort_values('log2_diff_PIS_minus_PS').to_string(index=False))
res.to_csv(r"D:\sc_data\project74\01_processed\GSE201926_target_genes.csv",index=False)
mat.to_csv(r"D:\sc_data\project74\01_processed\GSE201926_counts.csv")
# simple module scores
def zscore(g):
    x=log.loc[g]; return (x-x.mean())/x.std()
mt=pd.concat([zscore(g) for g in ['MT1F','MT1G','MT1H','MT1X','MT2A']],axis=1).mean(axis=1)
rec=pd.concat([zscore(g) for g in ['PGR','ESR1']],axis=1).mean(axis=1)
for name,s in [('MT_score',mt),('PGR_ESR1_score',rec),('MT_minus_rec',mt-rec)]:
    a=s[[c for c,x in zip(mat.columns,groups) if x=='PIS']]; b=s[[c for c,x in zip(mat.columns,groups) if x=='PS']]
    t,p=stats.ttest_ind(a,b,equal_var=False)
    print(name,'PIS',round(a.mean(),3),'PS',round(b.mean(),3),'diff',round(a.mean()-b.mean(),3),'p',round(p,4))
```
