## Supplementary Code for "GABRP loss and OXTR/INHBA gain mark a functional-resistance-associated state in progestin-insensitive endometrial lesions": gse251923_true.py

```
import scanpy as sc, pandas as pd, numpy as np, scipy.io, os
base=r"D:\sc_data\project74\02_public\GSE251923\extracted"
meta=pd.read_csv(r"D:\sc_data\project74\01_processed\GSE251923_cell_meta.csv",index_col=0)
samples={"A":("GSM7990051_case_A_matrix_sc.mtx.gz","GSM7990051_case_A_barcodes_sc.tsv.gz","GSM7990051_case_A_features_sc.tsv.gz"),
         "B":("GSM7990052_case_B_matrix_sc.mtx.gz","GSM7990052_case_B_barcodes_sc.tsv.gz","GSM7990052_case_B_features_sc.tsv.gz")}
frames=[]
for k,(m,b,f) in samples.items():
    M=scipy.io.mmread(os.path.join(base,m)).T.tocsr().astype(np.float32)
    feats=pd.read_csv(os.path.join(base,f),sep="\t",header=None)
    bars=pd.read_csv(os.path.join(base,b),sep="\t",header=None)[0].astype(str).values
    genes=feats[1].astype(str).values
    ad=sc.AnnData(M,obs=pd.DataFrame(index=[f"{x}-{k}" for x in bars]),var=pd.DataFrame(index=genes))
    ad.var_names_make_unique()
    sc.pp.normalize_total(ad,target_sum=1e4); sc.pp.log1p(ad)
    df=pd.DataFrame(index=ad.obs_names)
    for g in ["GABRP","OXTR","INHBA","PGR"]:
        df[g]=np.asarray(ad[:,g].X.toarray()).ravel() if g in ad.var_names else np.nan
    frames.append(df)
expr=pd.concat(frames)
meta=meta.loc[[x for x in expr.index if x in meta.index]]
expr=expr.loc[meta.index]
rows=[]
for g in ["GABRP","OXTR","INHBA","PGR"]:
    for ct in sorted(meta.celltype.unique()):
        m=meta.celltype.values==ct
        x=expr.loc[m,g].values.astype(float)
        rows.append((g,ct,int(m.sum()),float(np.nanmean(x)),float(np.nanmean(x>0)*100)))
pd.DataFrame(rows,columns=["gene","celltype","n_cells","mean_logexpr","pct_expressing"]).to_csv(r"D:\sc_data\project74\01_processed\GSE251923_target_true.csv",index=False)
print(pd.DataFrame(rows,columns=["gene","celltype","n_cells","mean_logexpr","pct_expressing"]).pivot(index="gene",columns="celltype",values="mean_logexpr").round(3).to_string())
print(pd.DataFrame(rows,columns=["gene","celltype","n_cells","mean_logexpr","pct_expressing"]).pivot(index="gene",columns="celltype",values="pct_expressing").round(1).to_string())
```
