## Supplementary Code for "GABRP loss and OXTR/INHBA gain mark a functional-resistance-associated state in progestin-insensitive endometrial lesions": make_fig1.py

```
import pandas as pd, numpy as np, os, sys, warnings
import matplotlib.pyplot as plt
from matplotlib.patches import FancyArrowPatch, Rectangle
from scipy import stats
warnings.filterwarnings("ignore")
sys.path.insert(0, r"F:\NY Finished and Holded\Project 72 文章Q Cd\04_图表")
sys.path.insert(0, r"F:\NY Finished and Holded\图件质检")
from style_natcommun import apply, PALETTE, panel_title
from figure_qa import audit_figure, print_report
apply()
ROOT = r"D:\sc_data\project74\01_processed"
TAB = r"F:\NY Finished and Holded\Project 74 文章S\03_数据与清单\正式表"
OUT = r"F:\NY Finished and Holded\Project 74 文章S\04_图表\主图"
os.makedirs(OUT, exist_ok=True)
COL = {"PIS":"#c65f5a","PS":"#4f8fbf","Tumor":"#c65f5a","Normal":"#4f8fbf","Ishikawa":"#4f8fbf","IshikawaPR":"#c65f5a"}

# ---------- loaders ----------
def load_gse201926():
    counts = pd.read_csv(os.path.join(ROOT,"GSE201926_counts.csv"), index_col=0).round().astype(int)
    cpm = np.log2(counts.div(counts.sum(0), axis=1)*1e6+1)
    groups = np.array(["PIS" if "PIS" in c else "PS" for c in counts.columns])
    des = pd.read_csv(os.path.join(ROOT,"GSE201926_deseq2_PIS_vs_PS.csv"), index_col=0)
    return counts, cpm, groups, des

def load_tcga():
    base=os.path.join(ROOT,"tcga_pilot")
    expr=pd.read_csv(os.path.join(base,"TCGA_UCEC.gz"),sep="\t",index_col=0)
    clin=pd.read_csv(os.path.join(base,"UCEC_clinical.tsv"),sep="\t",low_memory=False).set_index("sampleID")
    tum=[c for c in expr.columns if c.endswith("-01") and c in clin.index]
    nor=[c for c in expr.columns if c.endswith("-11") and c in clin.index]
    return expr, clin, tum, nor

def load_gse17025():
    sel=pd.read_csv(os.path.join(ROOT,"GSE17025_selected_genes.csv"),index_col=0)
    p=r"D:\sc_data\project74\02_public\GSE17025\GSE17025_series_matrix.txt.gz"
    import gzip
    gsms=None; hist=None
    with gzip.open(p,"rt",encoding="latin-1") as f:
        for line in f:
            if line.startswith("!Sample_geo_accession"):
                gsms=[x.strip('"') for x in line.rstrip("\n").split("\t")[1:]]
            if line.startswith("!Sample_characteristics_ch1") and "histology:" in line:
                hist=[x.strip('"') for x in line.rstrip("\n").split("\t")[1:]]
            if gsms and hist: break
    grp={g:("Tumor" if ("endometrioid" in h.lower() or "serous" in h.lower()) else "Normal") for g,h in zip(gsms,hist)}
    cols=[c for c in sel.columns if c.startswith("GSM")]
    return sel[cols], grp

def load_gse121367():
    p=r"D:\sc_data\project74\02_public\GSE121367\GSE121367_series_matrix.txt.gz"
    sm=pd.read_csv(p,sep="\t",comment="!",index_col=0,encoding="latin-1")
    probes={"GABRP":["A_23_P328545"],"OXTR":["A_33_P3413741"],"INHBA":["A_23_P122924"],"PGR":["A_23_P138938","A_32_P49199"]}
    out={}
    for g,ps in probes.items():
        ps=[x for x in ps if x in sm.index]
        out[g]=sm.loc[ps].apply(pd.to_numeric,errors="coerce").mean(axis=0)
    df=pd.DataFrame(out)
    ish=[c for c in df.index if c in ["GSM3433342","GSM3433343","GSM3433344"]]
    pr=[c for c in df.index if c in ["GSM3433345","GSM3433346","GSM3433347"]]
    return df.loc[ish+pr]

# ---------- Fig 1 ----------
counts,cpm,groups,des=load_gse201926()
fig=plt.figure(figsize=(7.1,6.4))
gs=fig.add_gridspec(2,3, height_ratios=[1.0,1.15], hspace=0.55, wspace=0.5)
# a design
ax=fig.add_subplot(gs[0,0]); ax.axis("off")
boxes=[("Discovery\nGSE201926\n6 PIS vs 6 PS",0.00,0.72),("Supportive\nTCGA / GSE17025\nGSE121367",0.52,0.72),("Localization\nGSE173682\n77,888 cells",0.24,0.22)]
for txt,x,y in boxes:
    ax.add_patch(Rectangle((x,y),0.46,0.20,facecolor="#eef3f7",edgecolor="#4f8fbf",lw=0.8))
    ax.text(x+0.23,y+0.10,txt,ha="center",va="center",fontsize=5.6)
ax.annotate("",xy=(0.52,0.82),xytext=(0.46,0.82),arrowprops=dict(arrowstyle="->",lw=0.8,color="#333"))
ax.annotate("",xy=(0.47,0.42),xytext=(0.35,0.70),arrowprops=dict(arrowstyle="->",lw=0.8,color="#333"))
ax.set_xlim(0,1); ax.set_ylim(0,1); panel_title(ax,"a","Study design")
# b volcano
ax=fig.add_subplot(gs[0,1])
x=des["log2FoldChange"].astype(float); y=-np.log10(des["padj"].clip(lower=1e-300))
sig=(des["padj"]<0.05)&(x.abs()>1)
ax.scatter(x[~sig],y[~sig],s=3,c="#d9d9d9",rasterized=True)
ax.scatter(x[sig],y[sig],s=4,c="#4f8fbf",alpha=.7,rasterized=True)
offsets={"GABRP":(3,3),"OXTR":(-30,8),"INHBA":(6,-12),"PGR":(3,3)}
for g in ["GABRP","OXTR","INHBA","PGR"]:
    if g in des.index:
        ax.scatter(x[g],y[g],s=18,c="#c65f5a",edgecolor="white",lw=.3,zorder=5)
        ax.annotate(g,(x[g],y[g]),xytext=offsets[g],textcoords="offset points",fontsize=6)
ax.axvline(-1,ls="--",lw=.5,c="#8a8a8a"); ax.axvline(1,ls="--",lw=.5,c="#8a8a8a")
ax.set_xlabel("log2 fold change (PIS/PS)"); ax.set_ylabel("−log10 adjusted P")
panel_title(ax,"b","Discovery volcano",dx_title=0.09)
# c key gene boxplots
ax=fig.add_subplot(gs[0,2])
genes=["GABRP","OXTR","INHBA","PGR"]; pos=[]; data=[]; colors=[]
for i,g in enumerate(genes):
    for j,grp in enumerate(["PS","PIS"]):
        vals=cpm.loc[g,groups==grp].values
        pos.append(i*1.0+(j-0.5)*0.32); data.append(vals); colors.append(COL[grp])
bp=ax.boxplot(data,positions=pos,widths=.26,patch_artist=True,showfliers=False)
for patch,c in zip(bp["boxes"],colors): patch.set_facecolor(c); patch.set_alpha(.65); patch.set_edgecolor("none")
for p,v in zip(pos,data): ax.scatter(np.random.normal(p,.03,len(v)),v,s=4,c="#333",alpha=.6,zorder=3)
ax.set_xticks(range(len(genes))); ax.set_xticklabels(genes,fontsize=6)
ax.set_ylabel("log2 CPM"); panel_title(ax,"c","Key genes")
# d heatmap
ax=fig.add_subplot(gs[1,0])
hm=pd.DataFrame({g:(cpm.loc[g]-cpm.loc[g].mean())/cpm.loc[g].std() for g in genes}).T
im=ax.imshow(hm.values,aspect="auto",cmap="RdBu_r",vmin=-2,vmax=2)
ax.set_yticks(range(len(genes))); ax.set_yticklabels(genes,fontsize=6)
ax.set_xticks([]); ax.set_xlabel("PIS (left) → PS (right)")
ax.axvline(5.5,color="k",lw=.7)
plt.colorbar(im,ax=ax,fraction=.04,pad=.02).ax.tick_params(labelsize=5)
panel_title(ax,"d","")
# e PGR retention
ax=fig.add_subplot(gs[1,1])
vals=[des.loc["PGR","log2FoldChange"],des.loc["ESR1","log2FoldChange"]]
ax.bar([0,1],vals,color=["#8a72c0","#9a9a9a"],width=.5)
ax.axhline(0,c="k",lw=.6)
ax.set_xticks([0,1]); ax.set_xticklabels(["PGR","ESR1"],fontsize=6)
ax.set_ylabel("log2FC (PIS/PS)"); ax.set_ylim(-1,1.2)
ax.text(0,vals[0]+.08,"n.s.",ha="center",fontsize=6)
panel_title(ax,"e","PGR mRNA")
# f GABRP unadjusted vs EPCAM-adjusted
ax=fig.add_subplot(gs[1,2])
gab=cpm.loc["GABRP",groups=="PIS"].mean()-cpm.loc["GABRP",groups=="PS"].mean()
vals=[gab,-2.59]
ax.bar(["Unadjusted","EPCAM\nadjusted"],vals,color=["#c65f5a","#8a72c0"],width=.55)
ax.axhline(0,c="k",lw=.6)
for i,v in enumerate(vals): ax.text(i,v-0.18,round(v,2),ha="center",fontsize=6)
ax.text(1,-2.45,"P=0.0056",ha="center",fontsize=5.8)
ax.set_ylabel("Group β (PIS − PS)"); ax.set_ylim(-3.2,0.3)
panel_title(ax,"f","EPCAM model")
fig.savefig(os.path.join(OUT,"Fig1.png"),dpi=300,bbox_inches="tight")
fig.savefig(os.path.join(OUT,"Fig1.pdf"),bbox_inches="tight")
rep=audit_figure(fig,label="Fig1"); print_report(rep)
plt.close(fig)
print("Fig1 done")
```
