## Supplementary Code for "GABRP loss and OXTR/INHBA gain mark a functional-resistance-associated state in progestin-insensitive endometrial lesions": make_fig2_3.py

```
import pandas as pd, numpy as np, os, sys, warnings, gzip
import matplotlib.pyplot as plt
from scipy import stats
warnings.filterwarnings("ignore")
sys.path.insert(0, r"F:\NY Finished and Holded\Project 72 文章Q Cd\04_图表")
sys.path.insert(0, r"F:\NY Finished and Holded\图件质检")
from style_natcommun import apply, PALETTE, panel_title
from figure_qa import audit_figure, print_report
apply()
ROOT=r"D:\sc_data\project74\01_processed"
OUT=r"F:\NY Finished and Holded\Project 74 文章S\04_图表\主图"
COL={"PIS":"#c65f5a","PS":"#4f8fbf","Tumor":"#c65f5a","Normal":"#4f8fbf","Ishikawa":"#4f8fbf","IshikawaPR":"#c65f5a"}

def box2(ax, a, b, labels, ylabel, title, letter):
    bp=ax.boxplot([a,b],widths=.5,patch_artist=True,showfliers=False)
    for patch,c in zip(bp["boxes"],[COL[labels[0]],COL[labels[1]]]):
        patch.set_facecolor(c); patch.set_alpha(.65); patch.set_edgecolor("none")
    for i,(v,c) in enumerate(zip([b,a],[labels[0],labels[1]])):
        ax.scatter(np.random.normal(i+1,.05,len(v)),v,s=6,c="#333",alpha=.5,zorder=3)
    ax.set_xticks([1,2]); ax.set_xticklabels(labels,fontsize=6)
    ax.set_ylabel(ylabel); panel_title(ax,letter,title,dx_title=0.09)

def load_tcga():
    base=os.path.join(ROOT,"tcga_pilot")
    expr=pd.read_csv(os.path.join(base,"TCGA_UCEC.gz"),sep="\t",index_col=0)
    clin=pd.read_csv(os.path.join(base,"UCEC_clinical.tsv"),sep="\t",low_memory=False).set_index("sampleID")
    tum=[c for c in expr.columns if c.endswith("-01") and c in clin.index]
    nor=[c for c in expr.columns if c.endswith("-11") and c in clin.index]
    return expr,clin,tum,nor

def load_gse17025():
    sel=pd.read_csv(os.path.join(ROOT,"GSE17025_selected_genes.csv"),index_col=0)
    p=r"D:\sc_data\project74\02_public\GSE17025\GSE17025_series_matrix.txt.gz"
    gsms=None; hist=None
    with gzip.open(p,"rt",encoding="latin-1") as f:
        for line in f:
            if line.startswith("!Sample_geo_accession"):
                gsms=[x.strip('"') for x in line.rstrip("\n").split("\t")[1:]]
            if line.startswith("!Sample_characteristics_ch1") and "histology:" in line:
                hist=[x.strip('"') for x in line.rstrip("\n").split("\t")[1:]]
            if gsms and hist: break
    grp={g:("Tumor" if ("endometrioid" in h.lower() or "serous" in h.lower()) else "Normal") for g,h in zip(gsms,hist)}
    cols=[c for c in sel.columns if c.startswith("GSM")]
    return sel[cols],grp

def load_gse121367():
    p=r"D:\sc_data\project74\02_public\GSE121367\GSE121367_series_matrix.txt.gz"
    sm=pd.read_csv(p,sep="\t",comment="!",index_col=0,encoding="latin-1")
    probes={"GABRP":["A_23_P328545"],"OXTR":["A_33_P3413741"],"INHBA":["A_23_P122924"],"PGR":["A_23_P138938","A_32_P49199"]}
    out={}
    for g,ps in probes.items():
        ps=[x for x in ps if x in sm.index]
        out[g]=sm.loc[ps].apply(pd.to_numeric,errors="coerce").mean(axis=0)
    df=pd.DataFrame(out)
    ish=["GSM3433342","GSM3433343","GSM3433344"]; pr=["GSM3433345","GSM3433346","GSM3433347"]
    return df.loc[ish+pr],ish,pr

expr,clin,tum,nor=load_tcga()
sel,g170=load_gse17025()
g121,ish,pr=load_gse121367()

# ---------------- Fig 2 ----------------
fig=plt.figure(figsize=(7.1,5.2))
gs=fig.add_gridspec(2,3,hspace=.55,wspace=.55,height_ratios=[1,1])
ax=fig.add_subplot(gs[0,0])
x1=pd.to_numeric(expr.loc["GABRP",tum],errors="coerce"); x0=pd.to_numeric(expr.loc["GABRP",nor],errors="coerce")
box2(ax,x1,x0,["Tumor","Normal"],"GABRP log2 TPM","TCGA-UCEC","a")
p=stats.ttest_ind(x1,x0,equal_var=False)[1]; ax.text(.5,.92,f"P={p:.1e}",transform=ax.transAxes,ha="center",fontsize=6)
ax=fig.add_subplot(gs[0,1])
g=sel.loc["GABRP"]
a=np.log2(np.array([g[c] for c in g.index if g170.get(c)=="Tumor"])+1); b=np.log2(np.array([g[c] for c in g.index if g170.get(c)=="Normal"])+1)
box2(ax,a,b,["Tumor","Normal"],"GABRP log2 intensity","GSE17025","b")
p=stats.ttest_ind(a,b,equal_var=False)[1]; ax.text(.5,.92,"P<0.001",transform=ax.transAxes,ha="center",fontsize=6)
ax=fig.add_subplot(gs[0,2])
box2(ax,g121.loc[pr,"GABRP"].values,g121.loc[ish,"GABRP"].values,["IshikawaPR","Ishikawa"],"GABRP log2 intensity","GSE121367","c")
p=stats.ttest_ind(g121.loc[pr,"GABRP"],g121.loc[ish,"GABRP"],equal_var=False)[1]; ax.text(.5,.92,f"P={p:.3f}",transform=ax.transAxes,ha="center",fontsize=6)
ax=fig.add_subplot(gs[1,0])
gx=pd.to_numeric(expr.loc["GABRP",tum],errors="coerce"); py=pd.to_numeric(expr.loc["PGR",tum],errors="coerce")
ax.scatter(gx,py,s=8,c="#4f8fbf",alpha=.6,edgecolor="none")
b1,b0=np.polyfit(gx,py,1); xx=np.linspace(gx.min(),gx.max(),50); ax.plot(xx,b1*xx+b0,c="#c65f5a",lw=1)
rho,p=stats.spearmanr(gx,py); ax.text(.05,.92,f"ρ={rho:.2f}\nP={p:.1e}",transform=ax.transAxes,fontsize=6,va="top")
ax.set_xlabel("GABRP (log2 TPM)"); ax.set_ylabel("PGR (log2 TPM)"); panel_title(ax,"d","GABRP–PGR",dx_title=0.09)
ax=fig.add_subplot(gs[1,1])
grade=clin.loc[tum,"neoplasm_histologic_grade"].astype(str).str.extract(r"(G[1-3])")[0]
gx=pd.to_numeric(expr.loc["GABRP",tum],errors="coerce")
data=[gx[grade.values==k].dropna().values for k in ["G1","G2","G3"]]
bp=ax.boxplot(data,widths=.55,patch_artist=True,showfliers=False)
for patch,c in zip(bp["boxes"],["#4f8fbf","#8a72c0","#c65f5a"]): patch.set_facecolor(c); patch.set_alpha(.65); patch.set_edgecolor("none")
for i,v in enumerate(data): ax.scatter(np.random.normal(i+1,.05,len(v)),v,s=5,c="#333",alpha=.4)
ax.set_xticks([1,2,3]); ax.set_xticklabels(["G1","G2","G3"],fontsize=6); ax.set_ylabel("GABRP (log2 TPM)")
p=stats.f_oneway(*data)[1]; ax.text(.5,.92,f"P={p:.3f}",transform=ax.transAxes,ha="center",fontsize=6)
panel_title(ax,"e","Grade")
ax=fig.add_subplot(gs[1,2]); ax.axis("off")
ax.text(0.0,1.0,"GABRP loss\n\n• tumor vs normal ↓ (GSE17025)\n• PGR/ESR1 correlation +\n• grade-associated (P=0.031)\n• epithelial-enriched",va="top",fontsize=5.8,linespacing=1.45)
panel_title(ax,"f","Summary")
fig.savefig(os.path.join(OUT,"Fig2.png"),dpi=300,bbox_inches="tight"); fig.savefig(os.path.join(OUT,"Fig2.pdf"),bbox_inches="tight")
rep=audit_figure(fig,label="Fig2"); print_report(rep); plt.close(fig); print("Fig2 done")

# ---------------- Fig 3 ----------------
fig=plt.figure(figsize=(7.1,5.0))
gs=fig.add_gridspec(2,3,hspace=.55,wspace=.55)
ax=fig.add_subplot(gs[0,0])
counts=pd.read_csv(os.path.join(ROOT,"GSE201926_counts.csv"),index_col=0).round().astype(int)
cpm=np.log2(counts.div(counts.sum(0),axis=1)*1e6+1); groups=np.array(["PIS" if "PIS" in c else "PS" for c in counts.columns])
pos=[]; data=[]; colors=[]
for i,g in enumerate(["OXTR","INHBA","PGR"]):
    for j,grp in enumerate(["PS","PIS"]):
        pos.append(i+(j-.5)*.32); data.append(cpm.loc[g,groups==grp].values); colors.append(COL[grp])
bp=ax.boxplot(data,positions=pos,widths=.26,patch_artist=True,showfliers=False)
for patch,c in zip(bp["boxes"],colors): patch.set_facecolor(c); patch.set_alpha(.65); patch.set_edgecolor("none")
for p,v in zip(pos,data): ax.scatter(np.random.normal(p,.03,len(v)),v,s=4,c="#333",alpha=.5)
ax.set_xticks(range(3)); ax.set_xticklabels(["OXTR","INHBA","PGR"],fontsize=6); ax.set_ylabel("log2 CPM")
panel_title(ax,"a","Discovery")
ax=fig.add_subplot(gs[0,1])
pos=[]; data=[]; colors=[]
for i,g in enumerate(["OXTR","INHBA","PGR"]):
    for j,(lab,ids) in enumerate([("Ishikawa",ish),("PR",pr)]):
        pos.append(i+(j-.5)*.32); data.append(g121.loc[ids,g].values); colors.append(COL["Ishikawa"] if lab=="Ishikawa" else COL["IshikawaPR"])
bp=ax.boxplot(data,positions=pos,widths=.26,patch_artist=True,showfliers=False)
for patch,c in zip(bp["boxes"],colors): patch.set_facecolor(c); patch.set_alpha(.65); patch.set_edgecolor("none")
for p,v in zip(pos,data): ax.scatter(np.random.normal(p,.02,len(v)),v,s=6,c="#333",alpha=.6)
ax.set_xticks(range(3)); ax.set_xticklabels(["OXTR","INHBA","PGR"],fontsize=6); ax.set_ylabel("log2 intensity")
panel_title(ax,"b","Cell model",dx_title=0.09)
ax=fig.add_subplot(gs[0,2])
mat=np.zeros((3,2))
for i,g in enumerate(["GABRP","OXTR","INHBA"]):
    for j,h in enumerate(["PGR","ESR1"]):
        mat[i,j]=stats.spearmanr(pd.to_numeric(expr.loc[g,tum],errors="coerce"),pd.to_numeric(expr.loc[h,tum],errors="coerce"))[0]
im=ax.imshow(mat,cmap="RdBu_r",vmin=-.3,vmax=.3,aspect="auto")
ax.set_xticks([0,1]); ax.set_xticklabels(["PGR","ESR1"],fontsize=6)
ax.set_yticks(range(3)); ax.set_yticklabels(["GABRP","OXTR","INHBA"],fontsize=6)
for i in range(3):
    for j in range(2): ax.text(j,i,f"{mat[i,j]:.2f}",ha="center",va="center",fontsize=5.5)
plt.colorbar(im,ax=ax,fraction=.05,pad=.03).ax.tick_params(labelsize=5)
panel_title(ax,"c","TCGA ρ",dx_title=0.09)
ax=fig.add_subplot(gs[1,0])
pos=[]; data=[]; colors=[]
for i,g in enumerate(["OXTR","INHBA"]):
    for j,(lab,grp) in enumerate([("Normal","Normal"),("Tumor","Tumor")]):
        vals=np.log2(np.array([sel.loc[g,c] for c in sel.columns if g170.get(c)==grp])+1)
        pos.append(i+(j-.5)*.32); data.append(vals); colors.append(COL[grp])
bp=ax.boxplot(data,positions=pos,widths=.26,patch_artist=True,showfliers=False)
for patch,c in zip(bp["boxes"],colors): patch.set_facecolor(c); patch.set_alpha(.65); patch.set_edgecolor("none")
for p,v in zip(pos,data): ax.scatter(np.random.normal(p,.03,len(v)),v,s=4,c="#333",alpha=.5)
ax.set_xticks(range(2)); ax.set_xticklabels(["OXTR","INHBA"],fontsize=6); ax.set_ylabel("log2 intensity")
panel_title(ax,"d","GSE17025",dx_title=0.09)
ax=fig.add_subplot(gs[1,1])
vals=[0.66,0.10,-2.24]
ax.bar([0,1,2],vals,color=["#c65f5a","#8a72c0","#4f8fbf"],width=.55)
ax.set_xticks([0,1,2]); ax.set_xticklabels(["D","C","T"],fontsize=6)
ax.axhline(0,c="k",lw=.6); ax.set_ylabel("PGR log2FC"); ax.set_xlabel("GSE"); ax.set_ylim(-3.6,1.4)
for i,v in enumerate(vals): ax.text(i,v+(.15 if v>=0 else -.25),f"{v:+.2f}",ha="center",fontsize=6)
panel_title(ax,"e","")
ax=fig.add_subplot(gs[1,2]); ax.axis("off")
ax.text(0,1.0,"OXTR/INHBA gain\n\n• PIS high\n• OXTR/INHBA: GSE173682 only\n• PGR mRNA not decreased",va="top",fontsize=6.0,linespacing=1.5)
panel_title(ax,"f","Summary")
fig.savefig(os.path.join(OUT,"Fig3.png"),dpi=300,bbox_inches="tight"); fig.savefig(os.path.join(OUT,"Fig3.pdf"),bbox_inches="tight")
rep=audit_figure(fig,label="Fig3"); print_report(rep); plt.close(fig); print("Fig3 done")
```
