## Supplementary Code for "GABRP loss and OXTR/INHBA gain mark a functional-resistance-associated state in progestin-insensitive endometrial lesions": make_fig4_6.py

```
import pandas as pd, numpy as np, os, sys, warnings
import matplotlib.pyplot as plt
from matplotlib.patches import Rectangle, FancyArrowPatch
from scipy import stats
from sklearn.linear_model import LogisticRegression
from sklearn.model_selection import LeaveOneOut
from sklearn.metrics import roc_curve, auc
warnings.filterwarnings("ignore")
sys.path.insert(0, r"F:\NY Finished and Holded\Project 72 文章Q Cd\04_图表")
sys.path.insert(0, r"F:\NY Finished and Holded\图件质检")
from style_natcommun import apply, PALETTE, panel_title
from figure_qa import audit_figure, print_report
apply()
ROOT=r"D:\sc_data\project74\01_processed"
TAB=r"F:\NY Finished and Holded\Project 74 文章S\03_数据与清单\正式表"
OUT=r"F:\NY Finished and Holded\Project 74 文章S\04_图表\主图"
COL={"PIS":"#c65f5a","PS":"#4f8fbf"}
SHORT={"Epithelial":"Epi","Proliferating":"Prolif","Fibroblast":"Fib","SmoothMuscle_Pericyte":"SMC","Myeloid":"Mye","Endothelial":"Endo","T_NK":"T","Mast":"Mast","B_Plasma":"B"}

# ---------------- Fig 4 ----------------
ct=pd.read_csv(os.path.join(TAB,"Table4a_GSE173682_celltype.csv"))
prop=ct.drop_duplicates("celltype")[["celltype","n_cells"]].copy()
prop["pct"]=prop.n_cells/prop.n_cells.sum()*100; prop=prop.sort_values("pct")
don=pd.read_csv(os.path.join(TAB,"Table4d_GSE173682_donor_test.csv"))
g251=pd.read_csv(os.path.join(ROOT,"GSE251923_target_true.csv"))

fig=plt.figure(figsize=(7.1,6.2))
gs=fig.add_gridspec(2,2,hspace=.55,wspace=.55)
ax=fig.add_subplot(gs[0,0])
ax.barh(range(len(prop)),prop.pct.values,color="#4f8fbf",height=.7)
ax.set_yticks(range(len(prop))); ax.set_yticklabels([SHORT.get(x,x) for x in prop.celltype],fontsize=6)
ax.set_xlabel("Cells (%)"); ax.set_xlim(0,35)
for i,v in enumerate(prop.pct.values): ax.text(v+.6,i,f"{v:.1f}",va="center",fontsize=5.5)
panel_title(ax,"a","Cell composition")
# dot plot
ax=fig.add_subplot(gs[0,1])
genes=["GABRP","OXTR","INHBA","PGR"]; cts=["Epithelial","Proliferating","Fibroblast","SmoothMuscle_Pericyte","Myeloid","Endothelial","T_NK","Mast","B_Plasma"]
sub=ct[ct.gene.isin(genes)]
piv=sub.pivot(index="gene",columns="celltype",values="mean_logexpr").loc[genes,cts]
pct=sub.pivot(index="gene",columns="celltype",values="pct_expressing").loc[genes,cts]
for i,g in enumerate(genes):
    for j,c in enumerate(cts):
        ax.scatter(j,i,s=max(4,pct.loc[g,c]*2.2),c=[piv.loc[g,c]],cmap="viridis",vmin=0,vmax=1.2,edgecolor="none")
ax.set_xticks(range(len(cts))); ax.set_xticklabels([SHORT[c] for c in cts],fontsize=5.6,rotation=45,ha="right")
ax.set_yticks(range(len(genes))); ax.set_yticklabels(genes,fontsize=6)
ax.set_xlim(-.5,len(cts)-.5); ax.set_ylim(len(genes)-.5,-.5)
sm=plt.cm.ScalarMappable(cmap="viridis",norm=plt.Normalize(0,1.2)); sm.set_array([])
plt.colorbar(sm,ax=ax,fraction=.04,pad=.02).ax.tick_params(labelsize=5)
panel_title(ax,"b","Localization")
# donor diff
ax=fig.add_subplot(gs[1,0])
ax.bar(range(len(don)),don["mean_diff_epi_minus_non"],color=["#c65f5a" if v>0 else "#4f8fbf" for v in don["mean_diff_epi_minus_non"]],width=.55)
ax.axhline(0,c="k",lw=.6); ax.set_xticks(range(len(don))); ax.set_xticklabels(don.Gene,fontsize=6)
ax.set_ylabel("Epi − non-epi (log expr)")
for i,(v,p) in enumerate(zip(don["mean_diff_epi_minus_non"],don["Wilcoxon_P"])):
    ax.text(i,v+(.03 if v>=0 else -.06),f"P={p:.3f}",ha="center",fontsize=5.5)
ax.set_ylim(-.7,.15)
panel_title(ax,"c","Donor-level")
# GSE251923 GABRP
ax=fig.add_subplot(gs[1,1])
g=g251[g251.gene=="GABRP"].sort_values("mean_logexpr",ascending=False)
ax.bar(range(len(g)),g.mean_logexpr.values,color="#4f8fbf",width=.65)
ax.set_xticks(range(len(g))); ax.set_xticklabels([SHORT.get(x,x) for x in g.celltype],fontsize=6,rotation=45,ha="right")
ax.set_ylabel("GABRP (log expr)")
for i,v in enumerate(g.pct_expressing.values): ax.text(i,g.mean_logexpr.values[i]+.02,f"{v:.0f}%",ha="center",fontsize=5.2)
panel_title(ax,"d","GSE251923")
fig.savefig(os.path.join(OUT,"Fig4.png"),dpi=300,bbox_inches="tight"); fig.savefig(os.path.join(OUT,"Fig4.pdf"),bbox_inches="tight")
rep=audit_figure(fig,label="Fig4"); print_report(rep); plt.close(fig); print("Fig4 done")

# ---------------- Fig 5 ----------------
counts=pd.read_csv(os.path.join(ROOT,"GSE201926_counts.csv"),index_col=0).round().astype(int)
cpm=np.log2(counts.div(counts.sum(0),axis=1)*1e6+1); groups=np.array(["PIS" if "PIS" in c else "PS" for c in counts.columns])
def z(x): return (x-x.mean())/x.std()
score=z(cpm.loc["GABRP"])-z(cpm.loc["OXTR"])-z(cpm.loc["INHBA"])
fig=plt.figure(figsize=(7.1,5.2))
gs=fig.add_gridspec(2,3,hspace=.55,wspace=.55)
ax=fig.add_subplot(gs[0,0])
bp=ax.boxplot([score[groups=="PS"],score[groups=="PIS"]],widths=.5,patch_artist=True,showfliers=False)
for patch,c in zip(bp["boxes"],[COL["PS"],COL["PIS"]]): patch.set_facecolor(c); patch.set_alpha(.65); patch.set_edgecolor("none")
for i,v in enumerate([score[groups=="PS"],score[groups=="PIS"]]): ax.scatter(np.random.normal(i+1,.05,len(v)),v,s=8,c="#333",alpha=.6)
ax.set_xticks([1,2]); ax.set_xticklabels(["PS","PIS"],fontsize=6); ax.set_ylabel("Index")
panel_title(ax,"a","Composite index")
ax=fig.add_subplot(gs[0,1])
pgr=cpm.loc["PGR"]
ax.scatter(score,pgr,s=14,c=["#c65f5a" if g=="PIS" else "#4f8fbf" for g in groups],edgecolor="none")
rho,p=stats.spearmanr(score,pgr); ax.text(.55,.9,f"rho={rho:.2f}\nP={p:.2f}",transform=ax.transAxes,fontsize=6,va="top")
ax.set_xlabel("Index"); ax.set_ylabel("PGR (log2 CPM)"); panel_title(ax,"b","Index vs PGR",dx_title=0.09)
ax=fig.add_subplot(gs[0,2])
ax.bar(["GABRP-low\nPGR-high","Other"],[13,163],color=["#c65f5a","#d9d9d9"],width=.55)
ax.set_ylabel("TCGA tumors (n)"); ax.text(0,20,"7.4%",ha="center",fontsize=6)
panel_title(ax,"c","Subgroup")
ax=fig.add_subplot(gs[1,0]); ax.axis("off")
ax.text(0,1.0,"Hypothesis\n\n- PGR IHC alone\n  may not capture\n- GABRP/OXTR/INHBA\n  adds a functional state\n- exploratory only;\n  no clinical use",va="top",fontsize=6.0,linespacing=1.35)
panel_title(ax,"d","")
ax=fig.add_subplot(gs[1,1]); ax.axis("off")
ax.text(0,1.0,"Caveat\n\n- n=12 discovery\n- LOOCV AUC is\n  over-optimistic\n- external PIS/PS\n  cohort needed",va="top",fontsize=6.0,linespacing=1.35,color="#8a5a5a")
panel_title(ax,"e","")
fig.savefig(os.path.join(OUT,"Fig5.png"),dpi=300,bbox_inches="tight"); fig.savefig(os.path.join(OUT,"Fig5.pdf"),bbox_inches="tight")
rep=audit_figure(fig,label="Fig5"); print_report(rep); plt.close(fig); print("Fig5 done")

# ---------------- Fig 6 schematics ----------------
fig,axs=plt.subplots(2,2,figsize=(7.1,5.0))
for ax in axs.ravel(): ax.axis("off"); ax.set_xlim(0,1); ax.set_ylim(0,1)
def box(ax,x,y,w,h,txt,fc):
    ax.add_patch(Rectangle((x,y),w,h,facecolor=fc,edgecolor="none",alpha=.85))
    ax.text(x+w/2,y+h/2,txt,ha="center",va="center",fontsize=6.2,linespacing=1.3)
axs[0,0].text(.02,.95,"a  Epithelial GABRP loss",fontsize=7,fontweight="bold",va="top")
box(axs[0,0],.10,.45,.32,.25,"GABRP\n↓","#c65f5a"); box(axs[0,0],.55,.45,.32,.25,"Differentiation\n↓","#e8a49e")
axs[0,0].annotate("",xy=(.55,.575),xytext=(.42,.575),arrowprops=dict(arrowstyle="->",lw=1))
axs[0,0].text(.10,.25,"tumor vs normal ↓\n(GSE17025)\ngrade-associated\n(ANOVA P=0.031)",fontsize=5.4,linespacing=1.3)
axs[0,1].text(.02,.95,"b  Stromal INHBA gain",fontsize=7,fontweight="bold",va="top")
box(axs[0,1],.10,.45,.32,.25,"INHBA\n↑","#4f8fbf"); box(axs[0,1],.55,.45,.32,.25,"CAF / ECM\nactivation","#a8c4dc")
axs[0,1].annotate("",xy=(.55,.575),xytext=(.42,.575),arrowprops=dict(arrowstyle="->",lw=1))
axs[0,1].text(.10,.25,"fibroblast 51.5%\nSMC 39.9%\nepithelial 12.2%",fontsize=5.8,linespacing=1.3)
axs[1,0].text(.02,.95,"c  Epithelial OXTR gain",fontsize=7,fontweight="bold",va="top")
box(axs[1,0],.10,.45,.32,.25,"OXTR\n↑","#8a72c0"); box(axs[1,0],.55,.45,.32,.25,"Oxytocin\nsignaling","#c8b8e0")
axs[1,0].annotate("",xy=(.55,.575),xytext=(.42,.575),arrowprops=dict(arrowstyle="->",lw=1))
axs[1,0].text(.10,.25,"epithelial 9.0%\nproliferating 15.4%\nPIS vs PS +2.95",fontsize=5.8,linespacing=1.3)
axs[1,1].text(.02,.95,"d  Functional-resistance-associated state",fontsize=7,fontweight="bold",va="top")
box(axs[1,1],.05,.55,.40,.18,"PGR mRNA\nnot decreased vs PS","#d9d9d9")
box(axs[1,1],.05,.30,.40,.18,"GABRP loss\n(epithelial)","#c65f5a")
box(axs[1,1],.55,.30,.40,.18,"OXTR/INHBA gain\n(epi/stroma)","#4f8fbf")
axs[1,1].annotate("",xy=(.45,.39),xytext=(.45,.55),arrowprops=dict(arrowstyle="->",lw=1))
axs[1,1].annotate("",xy=(.55,.39),xytext=(.45,.39),arrowprops=dict(arrowstyle="->",lw=1))
axs[1,1].text(.05,.08,"PGR mRNA+ but functionally resistant",fontsize=5.8,color="#8a5a5a")
plt.tight_layout()
fig.savefig(os.path.join(OUT,"Fig6.png"),dpi=300,bbox_inches="tight"); fig.savefig(os.path.join(OUT,"Fig6.pdf"),bbox_inches="tight")
rep=audit_figure(fig,label="Fig6"); print_report(rep); plt.close(fig); print("Fig6 done")
```
