## Supplementary Code for "GABRP loss and OXTR/INHBA gain mark a functional-resistance-associated state in progestin-insensitive endometrial lesions": make_figS1.py

```
import pandas as pd, numpy as np, os, sys, warnings
import matplotlib.pyplot as plt
from sklearn.linear_model import LogisticRegression
from sklearn.model_selection import LeaveOneOut
from sklearn.metrics import roc_curve, auc
from scipy import stats
warnings.filterwarnings("ignore")
sys.path.insert(0, r"F:\NY Finished and Holded\Project 72 文章Q Cd\04_图表")
sys.path.insert(0, r"F:\NY Finished and Holded\图件质检")
from style_natcommun import apply, panel_title
from figure_qa import audit_figure, print_report
apply()
ROOT=r"D:\sc_data\project74\01_processed"
OUT=r"F:\NY Finished and Holded\Project 74 文章S\04_图表\补充图"
os.makedirs(OUT,exist_ok=True)
counts=pd.read_csv(os.path.join(ROOT,"GSE201926_counts.csv"),index_col=0).round().astype(int)
cpm=np.log2(counts.div(counts.sum(0),axis=1)*1e6+1)
groups=np.array(["PIS" if "PIS" in c else "PS" for c in counts.columns])
def z(x): return (x-x.mean())/x.std()
score=z(cpm.loc["GABRP"])-z(cpm.loc["OXTR"])-z(cpm.loc["INHBA"])
y=(groups=="PIS").astype(int)
loo=LeaveOneOut(); pred=np.zeros(len(y))
for tr,te in loo.split(score.values.reshape(-1,1)):
    clf=LogisticRegression(max_iter=1000).fit(score.values[tr].reshape(-1,1),y[tr])
    pred[te]=clf.predict_proba(score.values[te].reshape(-1,1))[:,1]
fpr,tpr,_=roc_curve(y,pred); roc_auc=auc(fpr,tpr)
rng=np.random.default_rng(42); aucs=[]
for _ in range(1000):
    idx=rng.integers(0,len(y),len(y))
    if len(np.unique(y[idx]))<2: continue
    try:
        clf=LogisticRegression(max_iter=1000).fit(score.values[idx].reshape(-1,1),y[idx])
        p=clf.predict_proba(score.values.reshape(-1,1))[:,1]
        aucs.append(roc_curve(y,p)[0].shape[0] and auc(*roc_curve(y,p)[:2]))
    except Exception: pass
aucs=np.array(aucs)
fig=plt.figure(figsize=(6.2,5.0))
gs=fig.add_gridspec(2,2,hspace=.5,wspace=.45)
ax=fig.add_subplot(gs[0,0])
ax.plot(fpr,tpr,c="#c65f5a",lw=1.2); ax.plot([0,1],[0,1],ls="--",c="#8a8a8a",lw=.6)
ax.set_xlabel("1 − specificity"); ax.set_ylabel("Sensitivity"); ax.text(.55,.15,f"AUC={roc_auc:.2f}",fontsize=6)
panel_title(ax,"a","LOOCV ROC")
ax=fig.add_subplot(gs[0,1])
ax.hist(aucs,bins=np.linspace(.5,1.0,21),color="#4f8fbf",edgecolor="white",lw=.4)
ax.set_xlabel("Bootstrap AUC"); ax.set_ylabel("Frequency"); ax.text(.05,.9,f"median={np.median(aucs):.2f}",transform=ax.transAxes,fontsize=6,va="top")
panel_title(ax,"b","Bootstrap")
ax=fig.add_subplot(gs[1,0])
epi=cpm.loc["EPCAM"]
ax.scatter(score,epi,s=14,c=["#c65f5a" if g=="PIS" else "#4f8fbf" for g in groups],edgecolor="none")
rho,p=stats.spearmanr(score,epi); ax.text(.05,.9,f"ρ={rho:.2f}\nP={p:.2f}",transform=ax.transAxes,fontsize=6,va="top")
ax.set_xlabel("Index"); ax.set_ylabel("EPCAM (log2 CPM)"); panel_title(ax,"c","Index vs EPCAM")
ax=fig.add_subplot(gs[1,1])
pgr=cpm.loc["PGR"]; tert=pd.qcut(pgr,3,labels=["Low","Mid","High"])
data=[score[tert.values==k] for k in ["Low","Mid","High"]]
bp=ax.boxplot(data,widths=.55,patch_artist=True,showfliers=False)
for patch,c in zip(bp["boxes"],["#4f8fbf","#8a72c0","#c65f5a"]): patch.set_facecolor(c); patch.set_alpha(.65); patch.set_edgecolor("none")
for i,v in enumerate(data): ax.scatter(np.random.normal(i+1,.05,len(v)),v,s=8,c="#333",alpha=.6)
ax.set_xticks([1,2,3]); ax.set_xticklabels(["Low","Mid","High"],fontsize=6); ax.set_ylabel("Index"); ax.set_xlabel("PGR tertile")
panel_title(ax,"d","Index by PGR")
fig.savefig(os.path.join(OUT,"FigS1_ROC.png"),dpi=300,bbox_inches="tight"); fig.savefig(os.path.join(OUT,"FigS1_ROC.pdf"),bbox_inches="tight")
rep=audit_figure(fig,label="FigS1"); print_report(rep); plt.close(fig)
print("FigS1 done", "median AUC", round(float(np.median(aucs)),3), "n", len(aucs))
```
