## Supplementary Code for "GABRP loss and OXTR/INHBA gain mark a functional-resistance-associated state in progestin-insensitive endometrial lesions": make_figS2.py

```
import pandas as pd, numpy as np, os, sys, warnings
import matplotlib.pyplot as plt
warnings.filterwarnings("ignore")
sys.path.insert(0, r"F:\NY Finished and Holded\Project 72 文章Q Cd\04_图表")
sys.path.insert(0, r"F:\NY Finished and Holded\图件质检")
from style_natcommun import apply, panel_title
from figure_qa import audit_figure, print_report
apply()
TAB=r"F:\NY Finished and Holded\Project 74 文章S\03_数据与清单\正式表"
OUT=r"F:\NY Finished and Holded\Project 74 文章S\04_图表\补充图"
os.makedirs(OUT,exist_ok=True)
don=pd.read_csv(os.path.join(TAB,"Table4c_GSE173682_donor.csv"))
test=pd.read_csv(os.path.join(TAB,"Table4d_GSE173682_donor_test.csv")).set_index("Gene")
genes=["GABRP","OXTR","INHBA"]
colors={"GABRP":"#c65f5a","OXTR":"#8a72c0","INHBA":"#4f8fbf"}
fig=plt.figure(figsize=(6.2,5.0))
gs=fig.add_gridspec(2,2,hspace=.55,wspace=.45)
for i,g in enumerate(genes):
    ax=fig.add_subplot(gs[i//2,i%2])
    sub=don[don.gene==g].sort_values("sample")
    for _,r in sub.iterrows():
        ax.plot([0,1],[r.epithelial_mean,r.nonepithelial_mean],c="#9a9a9a",lw=.6,alpha=.7,zorder=1)
    ax.scatter(np.zeros(len(sub)),sub.epithelial_mean,s=12,c=colors[g],edgecolor="white",lw=.3,zorder=3)
    ax.scatter(np.ones(len(sub)),sub.nonepithelial_mean,s=12,c="#8a8a8a",edgecolor="white",lw=.3,zorder=3)
    ax.set_xticks([0,1]); ax.set_xticklabels(["Epithelial","Non-epithelial"],fontsize=6)
    ax.set_ylabel("Mean log expr")
    p=test.loc[g,"Wilcoxon_P"]
    ax.text(.5,.93,f"P={p:.3f}",transform=ax.transAxes,ha="center",fontsize=6)
    panel_title(ax,chr(97+i),g)
ax=fig.add_subplot(gs[1,1])
data=[don[don.gene==g]["diff"].values for g in genes]
bp=ax.boxplot(data,widths=.5,patch_artist=True,showfliers=False)
for patch,g in zip(bp["boxes"],genes): patch.set_facecolor(colors[g]); patch.set_alpha(.65); patch.set_edgecolor("none")
for i,(g,v) in enumerate(zip(genes,data)):
    ax.scatter(np.random.normal(i+1,.05,len(v)),v,s=10,c="#333",alpha=.6,zorder=3)
ax.axhline(0,c="k",lw=.6); ax.set_xticks([1,2,3]); ax.set_xticklabels(genes,fontsize=6)
ax.set_ylabel("Epithelial − non-epithelial")
panel_title(ax,"d","Δ per donor")
fig.savefig(os.path.join(OUT,"FigS2_paired_donor.png"),dpi=300,bbox_inches="tight"); fig.savefig(os.path.join(OUT,"FigS2_paired_donor.pdf"),bbox_inches="tight")
rep=audit_figure(fig,label="FigS2"); print_report(rep); plt.close(fig)
print("FigS2 done")
```
