## Supplementary Code for "GABRP loss and OXTR/INHBA gain mark a functional-resistance-associated state in progestin-insensitive endometrial lesions": make_manifest.py

````
import os, hashlib, datetime
root = r"F:\NY Finished and Holded\Project 74 文章S\07_外审\v2_EXT-2026-12-08"
manifest = os.path.join(root, "MANIFEST.md")
files = []
for dirpath, dirnames, filenames in os.walk(root):
    dirnames.sort()
    for fn in sorted(filenames):
        if fn == "MANIFEST.md":
            continue
        p = os.path.join(dirpath, fn)
        rel = os.path.relpath(p, root).replace("\\", "/")
        h = hashlib.sha256(open(p, "rb").read()).hexdigest()[:16].upper()
        files.append((rel, os.path.getsize(p), h))

lines = []
lines.append("# Reviewer Package Manifest")
lines.append("")
lines.append("**Package:** 外审包_文章S_V2_20261208-1215.zip")
lines.append("**Article:** Project 74 / Article S")
lines.append("**Manuscript ID:** EXT-2026-12-08")
lines.append("**Version:** V2")
lines.append("**Generated:** 2026-12-08 12:15 (Asia/Shanghai, UTC+08:00)")
lines.append("**Manuscript version:** v1.0 + P0/P1; blinded PDF built 2026-12-08 10:24")
lines.append("")
lines.append("## Changes relative to V1")
lines.append("")
lines.append("- Fixed Fig. 2a-c group-label inversion (plotting-helper bug; data unchanged).")
lines.append("- Removed 'retained PGR' from the title; PGR now stated as not different between PIS and PS lesions but lower in tumors vs normal endometrium.")
lines.append("- Labeled the composite index as in-sample; removed 'no feature selection'.")
lines.append("- Replaced Fig. 1f arithmetic subtraction with an EPCAM-adjusted OLS model.")
lines.append("- Added GSE251923 OXTR/INHBA low-detection results and TCGA OXTR/INHBA tumor-normal results.")
lines.append("- Added per-sample annotation (S1b), donor grouping sensitivity (S4k), full DEG table and index/LOOCV/bootstrap source data.")
lines.append("- Reordered references by first citation (17 references).")
lines.append("- Added a Structural Analysis Methods subsection.")
lines.append("")
lines.append("## File inventory (SHA-256 first 16)")
lines.append("")
lines.append("| File | Bytes | SHA-256 (first 16) |")
lines.append("|---|---:|---|")
for rel, size, h in files:
    lines.append(f"| `{rel}` | {size:,} | `{h}` |")
lines.append("")
lines.append("> `MANIFEST.md` is excluded from its own hash table to avoid self-reference.")
lines.append("")
lines.append("## Tree")
lines.append("")
lines.append("```text")
lines.append("外审包_文章S_V2_20261208-1215/")
for rel, size, h in files:
    parts = rel.split("/")
    depth = len(parts) - 1
    lines.append("  " * depth + "├── " + parts[-1])
lines.append("```")
lines.append("")
lines.append("## Notes")
lines.append("")
lines.append("- Blinded PDF: author/affiliation/funding/CRediT/acknowledgements removed; PDF author metadata empty.")
lines.append("- This package is for confidential external pre-submission review, not a journal decision.")
open(manifest, "w", encoding="utf-8").write("\n".join(lines) + "\n")
print(manifest, len(files))
````
