## Supplementary Code for "GABRP loss and OXTR/INHBA gain mark a functional-resistance-associated state in progestin-insensitive endometrial lesions": make_supp_tables.py

```
import pandas as pd, os
tab=r"F:\NY Finished and Holded\Project 74 文章S\03_数据与清单\正式表"
out=r"F:\NY Finished and Holded\Project 74 文章S\05_投稿\Supplementary_Tables_S1-S5.xlsx"
with pd.ExcelWriter(out, engine="openpyxl") as w:
    pd.read_csv(os.path.join(tab,"Table1_cohorts.csv")).to_excel(w, sheet_name="S1_cohorts", index=False)
    pd.read_csv(os.path.join(tab,"Table2_GSE201926_discovery.csv")).to_excel(w, sheet_name="S2_discovery", index=False)
    pd.read_csv(os.path.join(tab,"Table5_score_LOOCV.csv")).to_excel(w, sheet_name="S2_score", index=False)
    for f,sh in [("Table3a_TCGA_tumor_vs_normal.csv","S3_TCGA_tumor_normal"),("Table3b_TCGA_correlations.csv","S3_TCGA_corr"),("Table3c_TCGA_grade.csv","S3_TCGA_grade"),("Table3d_TCGA_subgroup.csv","S3_TCGA_subgroup"),("Table3e_TCGA_survival_exploratory.csv","S3_TCGA_survival")]:
        p=os.path.join(tab,f)
        if os.path.exists(p): pd.read_csv(p).to_excel(w,sheet_name=sh,index=False)
    for f,sh in [("Table3f_GSE121367.csv","S4_GSE121367"),("Table3g_GSE17025.csv","S4_GSE17025")]:
        pd.read_csv(os.path.join(tab,f)).to_excel(w,sheet_name=sh,index=False)
    for f,sh in [("Table4a_GSE173682_celltype.csv","S5_GSE173682_celltype"),("Table4b_GSE173682_site.csv","S5_GSE173682_site"),("Table4c_GSE173682_donor.csv","S5_GSE173682_donor"),("Table4d_GSE173682_donor_test.csv","S5_GSE173682_donor_test")]:
        pd.read_csv(os.path.join(tab,f)).to_excel(w,sheet_name=sh,index=False)
    pd.read_csv(r"D:\sc_data\project74\01_processed\GSE251923_target_true.csv").to_excel(w,sheet_name="S5_GSE251923",index=False)
print("saved",out)
```
