## Supplementary Code for "GABRP loss and OXTR/INHBA gain mark a functional-resistance-associated state in progestin-insensitive endometrial lesions": p1_epcam_qc.py

```
import pandas as pd, numpy as np, os, gzip, glob, json
from scipy import stats
import statsmodels.formula.api as smf
from statsmodels.stats.multitest import multipletests

ROOT74 = r"D:\sc_data\project74\01_processed"
ROOT75 = r"D:\sc_data\project75\01_processed"
TAB = r"F:\NY Finished and Holded\Project 74 文章S\03_数据与清单\正式表"
os.makedirs(TAB, exist_ok=True)

# ---------- 1. TCGA EPCAM-adjusted models ----------
base = os.path.join(ROOT74, "tcga_pilot")
expr = pd.read_csv(os.path.join(base, "TCGA_UCEC.gz"), sep="\t", index_col=0).apply(pd.to_numeric, errors="coerce")
expr = expr.groupby(level=0).mean()
clin = pd.read_csv(os.path.join(base, "UCEC_clinical.tsv"), sep="\t", low_memory=False).set_index("sampleID")
tum = [c for c in expr.columns if c.endswith("-01") and c in clin.index]
d = expr[tum].T[["GABRP","EPCAM","PGR","ESR1"]].dropna()
d["grade"] = clin.loc[d.index, "neoplasm_histologic_grade"].astype(str).str.extract(r"(G[1-3])")[0]
d = d.dropna(subset=["grade"])
m = smf.ols("GABRP ~ C(grade) + EPCAM", data=d).fit()
ci = m.conf_int()
model = pd.DataFrame({
    "term": m.params.index, "beta": m.params.values, "SE": m.bse.values,
    "t": m.tvalues.values, "P": m.pvalues.values,
    "CI_low": ci[0].values, "CI_high": ci[1].values,
})
model["n"] = int(m.nobs); model["R2"] = m.rsquared; model["model_F"] = m.fvalue; model["model_P"] = m.f_pvalue
model.to_csv(os.path.join(TAB, "S3h_EPCAM_grade_model.csv"), index=False)
print("grade model n", int(m.nobs), "R2", round(m.rsquared,3)); print(model.round(4).to_string(index=False))

def partial_spearman(x, y, z):
    rx, ry, rz = stats.rankdata(x), stats.rankdata(y), stats.rankdata(z)
    ex = rx - np.polyval(np.polyfit(rz, rx, 1), rz)
    ey = ry - np.polyval(np.polyfit(rz, ry, 1), rz)
    r, _ = stats.pearsonr(ex, ey)
    n = len(x); t = r * np.sqrt((n-3)/(1-r*r)); p = 2*stats.t.sf(abs(t), n-3)
    return r, p, n

rows = []
for partner in ["PGR","ESR1"]:
    r,p,n = partial_spearman(d["GABRP"].values, d[partner].values, d["EPCAM"].values)
    rows.append({"gene":"GABRP","partner":partner,"partial_spearman_rho":r,"P":p,"n":n,"adjusted_for":"EPCAM"})
pc = pd.DataFrame(rows)
pc.to_csv(os.path.join(TAB, "S3i_EPCAM_partial_corr.csv"), index=False)
print(pc.round(4).to_string(index=False))

# ---------- 2. GSE173682 per-sample QC/detection ----------
meta = pd.read_csv(os.path.join(ROOT74, "GSE173682_cell_meta.csv"), index_col=0)
true = pd.read_csv(os.path.join(ROOT74, "GSE173682_target_true_expr.csv"), index_col=0)
true = true.loc[meta.index]
base682 = r"D:\sc_data\project74\02_public\GSE173682\extracted"
rows = []
for s in meta["sample"].unique():
    sub = meta[meta["sample"] == s]
    gsm = sub["gsm"].iloc[0]
    b = glob.glob(os.path.join(base682, f"{gsm}_barcodes-*.tsv.gz"))[0]
    with gzip.open(b, "rt") as f:
        n_raw = sum(1 for _ in f)
    x = true.loc[sub.index, "GABRP"].values.astype(float)
    rows.append({"sample": s, "gsm": gsm, "tumor_site": sub["tumor_site"].iloc[0],
                 "histology": sub["histology"].iloc[0], "patient": sub["patient"].iloc[0],
                 "n_cells_raw": n_raw, "n_cells_qc": len(sub),
                 "median_n_genes": float(np.median(sub["n_genes"])),
                 "median_pct_mito": float(np.median(sub["pct_mito"])),
                 "GABRP_mean_logexpr": float(np.mean(x)),
                 "GABRP_pct": float(np.mean(x > 0) * 100),
                 "OXTR_pct": float(np.mean(true.loc[sub.index, "OXTR"].values > 0) * 100),
                 "INHBA_pct": float(np.mean(true.loc[sub.index, "INHBA"].values > 0) * 100)})
qc682 = pd.DataFrame(rows)
qc682.to_csv(os.path.join(TAB, "S4e_GSE173682_QC.csv"), index=False)
print(qc682.round(2).to_string(index=False))

# ---------- 3. GSE251923 per-sample QC/detection ----------
meta251 = pd.read_csv(os.path.join(ROOT74, "GSE251923_cell_meta.csv"), index_col=0)
base251 = r"D:\sc_data\project74\02_public\GSE251923\extracted"
samples = {"A": ("GSM7990051_case_A_matrix_sc.mtx.gz", "GSM7990051_case_A_barcodes_sc.tsv.gz", "GSM7990051_case_A_features_sc.tsv.gz"),
           "B": ("GSM7990052_case_B_matrix_sc.mtx.gz", "GSM7990052_case_B_barcodes_sc.tsv.gz", "GSM7990052_case_B_features_sc.tsv.gz")}
import scipy.io
import scanpy as sc
rows = []
for k, (mf, bf, ff) in samples.items():
    bpath = os.path.join(base251, bf)
    with gzip.open(bpath, "rt") as f:
        n_raw = sum(1 for _ in f)
    M = scipy.io.mmread(os.path.join(base251, mf)).T.tocsr().astype(np.float32)
    bars = pd.read_csv(bpath, sep="\t", header=None)[0].astype(str).values
    feats = pd.read_csv(os.path.join(base251, ff), sep="\t", header=None)
    genes = feats[1].astype(str).values
    ad = sc.AnnData(M, obs=pd.DataFrame(index=[f"{x}-{k}" for x in bars]), var=pd.DataFrame(index=genes))
    ad.var_names_make_unique()
    ad = ad[[x for x in ad.obs_names if x in meta251.index]].copy()
    sc.pp.normalize_total(ad, target_sum=1e4); sc.pp.log1p(ad)
    g = np.asarray(ad[:, "GABRP"].X.toarray()).ravel()
    sub = meta251.loc[ad.obs_names]
    rows.append({"sample": k, "n_cells_raw": n_raw, "n_cells_qc": len(sub),
                 "median_n_genes": float(np.median(sub["n_genes"])),
                 "median_pct_mito": float(np.median(sub["pct_mito"])),
                 "GABRP_mean_logexpr": float(np.mean(g)),
                 "GABRP_pct": float(np.mean(g > 0) * 100)})
qc251 = pd.DataFrame(rows)
qc251.to_csv(os.path.join(TAB, "S4f_GSE251923_QC.csv"), index=False)
print(qc251.round(2).to_string(index=False))

# ---------- 4. Endometrial-only sensitivity ----------
endo = meta[meta["tumor_site"] == "Endometrium"]
rows = []
for s in endo["sample"].unique():
    idx = endo.index[endo["sample"] == s]
    epi = idx[endo.loc[idx, "celltype"] == "Epithelial"]
    non = idx[endo.loc[idx, "celltype"] != "Epithelial"]
    if len(epi) < 20 or len(non) < 20: continue
    for g in ["GABRP", "OXTR", "INHBA"]:
        rows.append({"sample": s, "gene": g, "n_epithelial": len(epi), "n_nonepithelial": len(non),
                     "epithelial_mean": true.loc[epi, g].mean(), "nonepithelial_mean": true.loc[non, g].mean(),
                     "diff": true.loc[epi, g].mean() - true.loc[non, g].mean()})
don = pd.DataFrame(rows)
don.to_csv(os.path.join(TAB, "S4g_endometrial_only_donor.csv"), index=False)
tests = []
for g in ["GABRP", "OXTR", "INHBA"]:
    dd = don[don.gene == g]
    if len(dd) >= 4:
        w, p = stats.wilcoxon(dd["epithelial_mean"], dd["nonepithelial_mean"])
        tests.append({"gene": g, "n_samples": len(dd), "mean_diff": dd["diff"].mean(), "Wilcoxon_P": p})
tests = pd.DataFrame(tests)
tests.to_csv(os.path.join(TAB, "S4h_endometrial_only_test.csv"), index=False)
print(tests.round(4).to_string(index=False))
# cell-type means in endometrial-only
ct_rows = []
for g in ["GABRP", "OXTR", "INHBA"]:
    for ct in sorted(endo["celltype"].unique()):
        idx = endo.index[endo["celltype"] == ct]
        ct_rows.append({"gene": g, "celltype": ct, "n_cells": len(idx),
                        "mean_logexpr": true.loc[idx, g].mean(),
                        "pct_expressing": (true.loc[idx, g] > 0).mean() * 100})
pd.DataFrame(ct_rows).to_csv(os.path.join(TAB, "S4i_endometrial_only_celltype.csv"), index=False)
print("saved all")
```
