## Supplementary Code for "GABRP loss and OXTR/INHBA gain mark a functional-resistance-associated state in progestin-insensitive endometrial lesions": p1_gse17025_confound.py

```
import pandas as pd, numpy as np, gzip, os
from scipy import stats
import statsmodels.formula.api as smf

SERIES = r"D:\sc_data\project74\02_public\GSE17025\GSE17025_series_matrix.txt.gz"
PLAT = r"D:\sc_data\project74\03_ref\GPL570_platform.txt"
OUT = r"F:\NY Finished and Holded\Project 74 文章S\03_数据与清单\正式表"
os.makedirs(OUT, exist_ok=True)

# metadata
gsms=None; hist=None
with gzip.open(SERIES,"rt",encoding="latin-1") as f:
    for line in f:
        if line.startswith("!Sample_geo_accession"):
            gsms=[x.strip('"') for x in line.rstrip("\n").split("\t")[1:]]
        if line.startswith("!Sample_characteristics_ch1") and "histology:" in line:
            hist=[x.strip('"') for x in line.rstrip("\n").split("\t")[1:]]
        if gsms and hist: break
def grp(h):
    h=h.lower()
    if "endometrioid" in h or "serous" in h: return "Tumor"
    if any(k in h for k in ["atrophic","inactive","secretory","cystic atrophy"]): return "Normal"
    return "Exclude"
group={g:grp(h) for g,h in zip(gsms,hist)}

# platform
plat=pd.read_csv(PLAT,sep="\t",skiprows=18,low_memory=False)
plat.columns=[c.strip() for c in plat.columns]
print(plat.columns.tolist()[:14], flush=True)
plat["ID"]=plat["ID"].astype(str); plat["Gene Symbol"]=plat["Gene Symbol"].astype(str)
# series matrix
sm=pd.read_csv(SERIES,sep="\t",comment="!",index_col=0,encoding="latin-1")
sm.index=sm.index.astype(str)
sm=sm.apply(pd.to_numeric,errors="coerce")
sm=np.log2(sm+1)
print("series",sm.shape, flush=True)

genes=["GABRP","EPCAM","KRT8","KRT18","KRT19","ESR1","PGR"]
expr={}
for g in genes:
    gsym=plat["Gene Symbol"].fillna("").astype(str)
    probes=plat.loc[gsym.str.split(" /// ").apply(lambda xs: g in xs),"ID"].tolist()
    probes=[p for p in probes if p in sm.index]
    if not probes:
        print("NO PROBE",g, flush=True); continue
    sub=sm.loc[probes]
    # choose probe with highest mean
    best=sub.mean(axis=1).idxmax()
    expr[g]=sub.loc[best]
    print(g,best,round(float(sub.loc[best].mean()),2),len(probes), flush=True)
d=pd.DataFrame(expr).T.T
d["group"]=pd.Series(group)
d=d.dropna()
d=d[d["group"]!="Exclude"]
d["group"]=pd.Categorical(d["group"],categories=["Normal","Tumor"])
print("n",len(d),d.group.value_counts().to_dict(), flush=True)

# epithelial score
markers=["EPCAM","KRT8","KRT18","KRT19"]
z=(d[markers]-d[markers].mean())/d[markers].std()
d["epi_score"]=z.mean(axis=1)

models={
 "unadjusted":"GABRP ~ group",
 "EPCAM":"GABRP ~ group + EPCAM",
 "epithelial_score":"GABRP ~ group + epi_score",
 "ESR1_PGR":"GABRP ~ group + ESR1 + PGR",
 "EPCAM_ESR1_PGR":"GABRP ~ group + EPCAM + ESR1 + PGR",
 "epi_score_ESR1_PGR":"GABRP ~ group + epi_score + ESR1 + PGR",
}
rows=[]
for name,f in models.items():
    m=smf.ols(f,data=d).fit()
    term="group[T.Tumor]"
    b=m.params[term]; ci=m.conf_int().loc[term]; p=m.pvalues[term]
    rows.append({"model":name,"n":int(m.nobs),"group_beta":b,"CI_low":ci[0],"CI_high":ci[1],"P":p,"R2":m.rsquared})
mod=pd.DataFrame(rows)
mod.to_csv(os.path.join(OUT,"S3j_GSE17025_adjusted_models.csv"),index=False)
print(mod.round(4).to_string(index=False), flush=True)

# marker correlations
rows=[]
for g in ["EPCAM","KRT8","KRT18","KRT19","ESR1","PGR","epi_score"]:
    r,p=stats.spearmanr(d["GABRP"],d[g])
    rows.append({"gene":"GABRP","marker":g,"spearman_rho":r,"P":p,"n":len(d)})
cor=pd.DataFrame(rows)
cor.to_csv(os.path.join(OUT,"S3k_GSE17025_marker_corr.csv"),index=False)
print(cor.round(4).to_string(index=False), flush=True)
# tumor-only correlations
dt=d[d.group=="Tumor"]
rows=[]
for g in ["EPCAM","KRT8","KRT18","KRT19","ESR1","PGR","epi_score"]:
    r,p=stats.spearmanr(dt["GABRP"],dt[g])
    rows.append({"gene":"GABRP","marker":g,"spearman_rho":r,"P":p,"n":len(dt)})
pd.DataFrame(rows).to_csv(os.path.join(OUT,"S3k_GSE17025_tumor_marker_corr.csv"),index=False)
```
