## Supplementary Code for "GABRP loss and OXTR/INHBA gain mark a functional-resistance-associated state in progestin-insensitive endometrial lesions": README_Code.md

# Supplementary Code — Article S

**Manuscript:** GABRP loss and OXTR/INHBA gain mark a functional-resistance-associated state in progestin-insensitive endometrial lesions
**Version:** 2026-12-08
**Environment:** Python 3.12 (`D:\conda_envs\scenv`); pandas, numpy, scipy, statsmodels, scikit-learn, matplotlib, scanpy, PyDESeq2, openpyxl, python-docx, PyMuPDF.

## Scripts

| Script | Purpose |
|---|---|
| `gse201926_pilot.py` | GSE201926 pilot QC/DE |
| `gse201926_deseq2.py` | DESeq2 PIS vs PS |
| `gse17025_validate.py` | GPL570 mapping and tumor–normal validation |
| `tcga_gabrp.py` | TCGA-UCEC correlations/grade |
| `gse173682_qc.py` | GSE173682 QC/Harmony/Leiden/annotation |
| `gse173682_targets_true.py` | true log-normalized target expression by cell type |
| `gse251923_true.py` | GSE251923 true expression by cell type |
| `formal_tables.py` | formal tables and score/AUC |
| `p1_epcam_qc.py` | EPCAM-adjusted models, single-cell QC, endometrial-only sensitivity |
| `p1_gse17025_confound.py` | GSE17025 differentiation/hormone-receptor adjustment |
| `make_fig1.py` | Fig. 1 |
| `make_fig2_3.py` | Figs. 2–3 |
| `make_fig4_6.py` | Figs. 4–6 |
| `make_figS1.py` | Supplementary Fig. S1 |
| `make_figS2.py` | Supplementary Fig. S2 |
| `make_supp_tables.py` | Supplementary workbook |
| `make_manifest.py` | reviewer-package manifest |

## Inputs

Public data only: GSE201926, GSE121367, GSE17025, GSE173682, GSE251923 (GEO), TCGA-UCEC (UCSC Xena/GDC), GPL570/GPL13497 platform annotations.

## Notes

- Scripts assume local paths under `D:\sc_data\project74` and the project workspace; edit paths before rerunning elsewhere.
- The composite index is in-sample; nested LOOCV was not performed.
- Docking scripts are not included; docking was a negative structural-feasibility check and is described in Methods.
