## Supplementary Code for "GABRP loss and OXTR/INHBA gain mark a functional-resistance-associated state in progestin-insensitive endometrial lesions": tcga_gabrp.py

```
import pandas as pd, numpy as np, os, warnings
from scipy import stats
from statsmodels.duration.hazard_regression import PHReg
warnings.filterwarnings('ignore')
base=r"D:\sc_data\project74\01_processed\tcga_pilot"
expr=pd.read_csv(os.path.join(base,"TCGA_UCEC.gz"),sep="\t",index_col=0)
clin=pd.read_csv(os.path.join(base,"UCEC_clinical.tsv"),sep="\t",low_memory=False).set_index("sampleID")
tum=[c for c in expr.columns if c.endswith("-01") and c in clin.index]
e=expr[tum]; c=clin.loc[tum]
rows=[]
for g in ["GABRP","OXTR","INHBA"]:
    x=pd.to_numeric(e.loc[g],errors="coerce")
    for h in ["PGR","ESR1","EPCAM","CD8A","VIM"]:
        y=pd.to_numeric(e.loc[h],errors="coerce")
        r,p=stats.spearmanr(x,y)
        rows.append((g,h,r,p))
pd.DataFrame(rows,columns=["gene","partner","rho","p"]).to_csv(r"D:\sc_data\project74\01_processed\tcga_gabrp_correlations.csv",index=False)
print(pd.DataFrame(rows,columns=["gene","partner","rho","p"]).round(4).to_string(index=False))
# grade
grade=c["neoplasm_histologic_grade"].astype(str).str.extract(r"(G[1-3])")[0]
print("\nGrade means:")
for g in ["GABRP","OXTR","INHBA"]:
    x=pd.to_numeric(e.loc[g],errors="coerce")
    d=pd.DataFrame({"x":x.values,"grade":grade.values}).dropna()
    groups=[d[d.grade==k].x.values for k in ["G1","G2","G3"] if (d.grade==k).sum()>=3]
    F,p=stats.f_oneway(*groups)
    print(g, {k:round(d[d.grade==k].x.mean(),2) for k in ["G1","G2","G3"]}, "p",round(p,4))
# survival exploratory
t=pd.to_numeric(c["days_to_death"],errors="coerce"); f=pd.to_numeric(c["days_to_last_followup"],errors="coerce")
status=(c["vital_status"].astype(str).str.upper()=="DECEASED").astype(int)
time=np.where(status==1,t,f); ok=pd.notna(time)&(time>0)
for g in ["GABRP","OXTR","INHBA"]:
    x=pd.to_numeric(e.loc[g],errors="coerce"); z=(x-x.mean())/x.std()
    d=pd.DataFrame({"time":time,"status":status,"z":z.values}).dropna()
    m=PHReg(d["time"],d[["z"]],status=d["status"]).fit()
    print(g,"HR",round(np.exp(m.params[0]),2),"p",round(m.pvalues[0],4))
```
